# Fast and reproducible sign-flipping methods for source-level M/EEG parcel time courses

**DOI:** 10.64898/2026.12.02.769701

**Authors:** SungJun Cho, Oiwi Parker Jones, Mark Woolrich, Chetan Gohil

## Abstract

Source reconstruction of magnetoencephalography (MEG) and electroencephalography (EEG) data using unconstrained or data-driven source orientations can leave reconstructed dipole or parcel time courses with an arbitrary sign. Because each session is typically source reconstructed independently, this sign can differ across sessions. Resolving these sign inconsistencies is imperative for group-level analyses such as task-evoked responses and functional connectivity estimation, since opposite signs cancel when averaged across sessions. ‘Sign flipping’ aims to resolve this issue by flipping signs of each time course to maximise their alignment between sessions based on correlations between time-delay embedded covariances. Existing approaches rely on stochastic search, in which subsets of dipoles or parcels are repeatedly flipped and changes that improve the objective are retained. However, this procedure is computationally expensive and sensitive to the particular random draws and does not guarantee either optimality or reproducibility. Here, we show that sign ambiguity from the source reconstruction can be formulated as an instance of the ℤ_2_ synchronisation problem, connecting sign-flipping to a well-studied class of problems in statistical physics and combinatorial optimisation. We introduce three methods: a semidefinite programming (SDP) relaxation, spectral synchronisation, and loopy belief propagation, each followed by greedy refinement of the exact objective function. This reformulation turns an apparently vast combinatorial search into a compact optimisation problem whose solution is deterministic or minimally sensitive to random initialisation. Across three M/EEG datasets (resting-state and task), the proposed methods run approximately 160 to more than 2,000 times faster than random search while yielding better solutions. We further show that the resulting sign-flipped data preserve both static and dynamic network features. We outline the theoretical and empirical trade-offs of each method and recommend SDP as the default for typical use cases. All methods are openly available through a standalone software package `osl-signflip`.

## 1 Introduction

When magnetoencephalography (MEG) and electroencephalography (EEG) data are reconstructed into source space, sensor-level recordings are mapped onto current dipoles distributed throughout the brain. Each resulting dipole can be described by an orientation and an associated scalar time course, whose sign is defined relative to the chosen orientation (Sarvas, 1987; Hämäläinen et al., 1993). If the source orientation is unconstrained or estimated in a data-driven manner, its direction is inherently ambiguous: an orientation vector and the same vector pointing in the opposite direction provide equally valid descriptions of the same source. The corresponding reconstructed time courses therefore differ only by a sign while reflecting the same underlying physical activity. Consequently, these source time courses can exhibit arbitrary polarity across cortical locations, sessions, and subjects (Vidaurre et al., 2016), which we refer to as the *dipole sign ambiguity* problem.

This sign ambiguity arises in several commonly used source reconstruction procedures. For instance, in volumetric scalar beamformers such as Linearly Constrained Minimum Variance (LCMV) and Dynamic Imaging of Coherent Sources (DICS) beamformers, the orientation that maximises output power is obtained as an eigenvector of a generalised eigenvalue problem and is therefore indeterminate up to a sign (Van Veen et al., 1997; Gross et al., 2001; Sekihara et al., 2004). The same ambiguity occurs when a free-orientation solution is reduced to a single time course using singular value decomposition (Bro et al., 2008). A further sign indeterminacy can be introduced during parcellation, too. When dipoles are grouped into regions according to an anatomical or functional parcellation and represented by the leading principal component across constituent voxels (Colclough et al., 2015; van Es et al., 2025), the resulting parcel time course inherits the arbitrary sign of the decomposition. As a result, the final reconstructed data may contain polarities that vary independently across parcels and sessions.

It is important to note that the practical importance of this ambiguity depends on the analysis being performed. Many commonly used measures, including power, amplitude envelopes, and magnitude coherence, are invariant to signal sign, which is why envelope-based studies of resting-state networks generally do not require sign correction (Brookes et al., 2011; Hipp et al., 2012; Baker et al., 2014). By contrast, analyses that depend on the signed signal are directly affected. These include averaging evoked responses across sessions (Doualot and Achim, 2021; van Es et al., 2025), estimating signed connectivity measures such as correlation or lagged covariance between brain regions (Quinn et al., 2018), and fitting multivariate generative models to raw time courses across subjects, such as the time-delay-embedded hidden Markov model (TDE-HMM; Vidaurre et al., 2018; Gohil et al., 2024). In such settings, inconsistent polarity across subjects or sessions can cause genuine inter-regional relationships to cancel at the group level (Vidaurre et al., 2018), thereby obscuring meaningful neural structure and compromising subsequent inference. Establishing a consistent polarity across recordings, hereafter referred to as *sign-flipping*, is therefore a prerequisite step in source-space M/EEG analysis.

There are three existing strategies that can be used to address this ambiguity. First, source orientation can be fixed to the cortical normal on a subject-specific surface mesh, as in minimum-norm estimation (MNE), dynamic statistical parametric mapping (dSPM), and standardised low-resolution brain electromagnetic tomography (sLORETA) (Hämäläinen and Ilmoniemi, 1994; Dale et al., 2000; Pascual-Marqui, 2002; Lin et al., 2006; Gramfort et al., 2013). In this case, the sign denotes current along the outward normal direction and is aligned across subjects by the anatomy1. This approach, however, has important limitations. It depends on accurate cortical surface extraction and co-registration between MEG and magnetic resonance imaging (MRI), with orientation errors in either potentially degrading the solution (Hillebrand and Barnes, 2003). It also precludes the data-driven, power-maximising orientation that contributes to the signal-to-noise advantage of volumetric scalar beamformers (Hillebrand and Barnes, 2003; Sekihara et al., 2004) and can therefore impose a suboptimal orientation constraint. Moreover, this strategy does not resolve the ambiguity introduced when parcel time courses are derived by principal component analysis (PCA), because the PCA decomposition can reintroduce an arbitrary sign irrespective of the underlying dipole orientations (Cho et al., 2026).

A second strategy is to restrict analyses to sign-invariant features, as described above. This avoids the ambiguity altogether, but only at the cost of discarding phase-sensitive information and excluding analyses that depend directly on the signed time series. In particular, it is incompatible with methods that average sign-dependent measures across sessions, e.g., evoked responses and coherence/phase-locking. This includes network dynamic methods such as the TDE-HMM (Vidaurre et al., 2018), DyNeMo (Gohil et al., 2022), and DyNeStE (Cho et al., 2026).

The third strategy overcomes these problems by aligning signs directly from the data. Focusing on parcellated data, Vidaurre et al. (2016, 2018) proposed selecting, for each session, the combination of sign flips that maximises agreement between its (lagged) partial correlations and those of the remaining sessions. They noted that this formulation constitutes an integer programme whose exact solution is NP-hard and therefore used a heuristic greedy search with multiple random initialisations. Its descendant in van Es et al. (2025) instead matches each session’s TDE covariance to that of a template session by maximising the Pearson correlation between the two matrices. The algorithm performs a stochastic search in which random subsets of parcels are flipped, improvements are retained, and the procedure is repeated several times. However, this approach comes with three computational limitations. First, each flip requires re-evaluating the full covariance-based objective, making the procedure computationally expensive. Second, the search likely converges to a local optimum whose quality depends on the random draws, so different seeds can produce different sign assignments and hence different downstream data. Third, because it follows an accept-if-improves heuristic, it provides neither an optimality guarantee nor a principled theoretical characterisation of the relationship between the obtained solution and the objective.

In this work, we overcome the computational limitations of Vidaurre et al. (2016, 2018) and van Es et al. (2025) by recognising the underlying mathematical structure of the problem. Consider a set of items, each associated with an unknown sign, from which we observe noisy pairwise evidence indicating whether two items are likely to share the same sign or have opposite signs. Recovering the sign configuration that is most consistent with this evidence is called the ℤ_2_ *synchronisation problem* (Singer, 2011; Abbe et al., 2014; Cucuringu, 2015), which is equivalent to finding the ground state of an Ising model and is NP-hard in general (Barahona, 1982). We show that sign-flipping can be cast directly in this form: the objective used by the existing pipeline is, up to negligible terms, a ℤ_2_ synchronisation objective in which the pairwise evidence between parcels is determined by the covariance structure of the session and template. This reformulation is important because ℤ_2_ synchronisation, unlike a generic combinatorial search, admits well-studied inferential approximations and relaxations that replace the discrete sign constraint with a tractable surrogate and can therefore be solved in polynomial time, albeit without necessarily recovering the discrete optimum. The methods introduced here are based on three such approaches—spectral relaxation, semidefinite programming, and message passing—whose theoretical properties have been extensively studied in the optimisation and statistical physics literatures (Goemans and Williamson, 1995; Javanmard et al., 2016; Bandeira et al., 2017; Perry et al., 2018).

We build on this reformulation and introduce three sign-flipping methods: spectral synchronisation, semidefinite programming (SDP) relaxation, and loopy belief propagation (BP), each followed by greedy refinement of the exact objective. We first formulate the sign-flipping problem, establish its connection to ℤ_2_ synchronisation, and derive the three methods formally. We then compare these methods with the existing random-search approach. Their performance is evaluated on three datasets spanning modalities and experimental conditions; the criteria include after-flip agreement with the template, computational cost, sensitivity to random initialisations, and whether the choice of sign-flipping method affects downstream static and dynamic network features. We then characterise the theoretical and empirical trade-offs among the three approaches and provide practical recommendations for their use. Throughout, we focus mainly on applying these methods to parcel time courses; in principle, however, they apply equally to unparcellated source data, such as dipole time courses on a volumetric grid (Section 4).

Our main contributions are:

- A reformulation of sign-flipping as a ℤ_2_ synchronisation problem, together with three new proposed methods.
- A comparison with the existing random-search approach across three parcellated datasets, showing that the proposed methods are two to three orders of magnitude faster while yielding equal or better solutions.
- Evidence that the choice of sign-flipping method does not materially alter downstream static or dynamic network features.
- Practical guidance on the trade-offs among the methods, with SDP recommended as the default for typical use cases, along with an open-source implementation released as a standalone software package.

## 2 Methods

In this section, we formalise sign ambiguity in parcel time courses as an optimisation problem, show that it is an instance of ℤ_2_ synchronisation, and delineate the existing random search approach and the three proposed methods. We then describe the datasets, how the methods were applied, and the analyses used to compare them.

### 2.1 Problem Formulation

As established in Section 1, the sign of each parcel time course resulting from beamforming and parcellation is arbitrary (Fig. 1a). However, it is not invisible. Flipping the sign of one parcel inverts its covariance with every other parcel while leaving all remaining pairs unchanged. Thus, when a recording session is compared with a reference whose signs are fixed, agreement between their covariance structures provides pairwise evidence about which parcels should be flipped. Here, we first describe what the ℤ_2_ synchronisation problem is and demonstrate why it is identical to our problem of sign-flipping.

**Figure 1:**
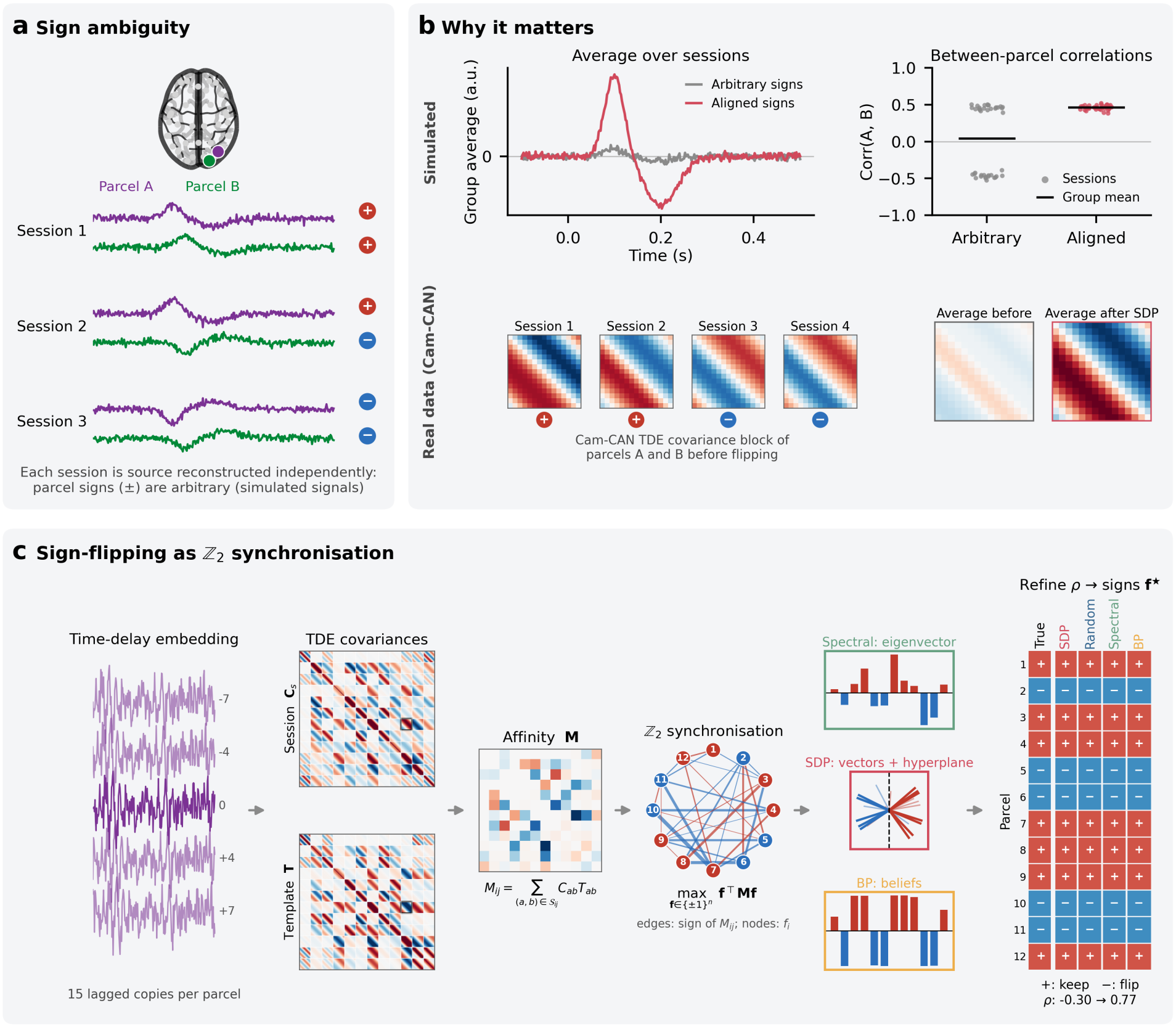
Overview of the sign-flipping problem and the proposed computational methods. **(a)** Because each session is source reconstructed independently, every parcel time course has an arbitrary sign (±) that may vary across sessions. **(b)** Consequences of inconsistent signs. Top row (simulated data): arbitrary signs across sessions cause the group-averaged response to cancel and the correlation between two parcels to vary in sign, yielding a group mean close to zero. Aligning the signs restores both the evoked response and the inter-parcel correlation. Bottom row (real Cam-CAN data): TDE covariance blocks for two example parcels in four sessions, shown with their respective signs before alignment, alongside the covariance blocks averaged across all *N* = 95 non-template sessions before and after SDP-based sign alignment. **(c)** Illustration of the proposed approach using a simulated session with 12 parcels and known signs. Each parcel time course is time-delay embedded, and the resulting session TDE covariance matrix **C**_*s*_ is compared with the template covariance matrix **T** to construct the affinity matrix **M** (Equation 2). The signs are then found by solving a ℤ_2_ synchronisation problem (Equation 3). Graph edges show the 30 strongest affinities (coloured by sign), and nodes show the signs recovered for each parcel. The problem is solved using spectral synchronization (leading eigenvectors), SDP (unit vectors projected onto two dimensions, with the rounding hyperplane shown as a dashed line), or BP (beliefs). Each solution is followed by greedy refinement of the correlation objective *ρ* (Section 2.2). The rightmost panel shows the true signs alongside the final sign assignments obtained by all methods, including random search (+: keep; −: flip); in this example, every method recovers the true signs.

#### 2.1.1 What is ℤ_2_ synchronisation?

*Consider n* items, each carrying an unknown sign. The signs cannot be observed directly, but for each pair of items *i* and *j* we have a noisy measurement *W*_*ij*_ of their relative sign: a positive *W*_*ij*_ suggests that the two items share a sign, a negative *W*_*ij*_ that they differ, and |*W*_*ij*_| reflects the strength of the evidence. These measurements form a symmetric matrix **W** *∈ ℝ*^*n*×*n*^ with zero diagonal. **W** is the known input to the problem. It is computed from the data before any signs are chosen and stays fixed throughout. The unknowns are the signs, which are to be recovered from **W**.

To recover them, each candidate sign assignment **f** = (*f*_1_, … , *f*_*n*_) ∈{− 1, +1}^*n*^ is scored against the evidence. For each pair, *W*_*ij*_*f*_*i*_*f*_*j*_ = + | *W*_*ij*_ | if the assignment agrees with the measured relative sign and −| *W*_*ij*_| if it contradicts it. Summing over all pairs therefore gives the difference between the total strength of the evidence that the assignment satisfies and that of the evidence it violates. The best assignment is the one that maximises the score

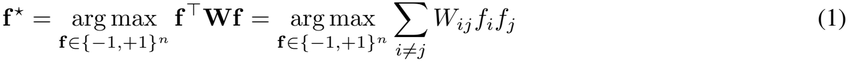

(Singer, 2011; Abbe et al., 2014; Cucuringu, 2015). In statistical physics, the signs are conceived as spins, **W** their pairwise couplings, and Equation 1 seeking the ground state of an Ising model with energy 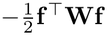^2^. For couplings of mixed signs, the problem is NP-hard (Barahona, 1982): the number of possible candidate assignments grows as 2^*n*^, and no polynomial-time algorithm is known to guarantee the optimum in general. However, several tractable relaxations are available, forming the basis of Sections 2.2.3–2.2.5. Because **f** and − **f** have identical objective values, the global sign is not identifiable and must be fixed by convention.

#### 2.1.2 Sign-flipping as ℤ_2_ synchronisation

Let **x**_*s*_(*t*) ∈ *ℝ*^*n*^ denote the source-reconstructed parcel time courses of recording session *s*, where *n* denotes the number of parcels. In the context of ℤ_2_ synchronisation, parcels are the *items* to be synchronised and *f*_*i*_ is the sign applied to parcel *i*. To infer the signs **f** , we need to define suitable pairwise evidence. The evidence used for synchronisation here is derived from the covariance between parcels, making its construction a key methodological consideration. As illustrated in Figure 1c, we obtain this evidence by (1) computing a sign-sensitive covariance matrix for each session, (2) comparing it with that of a reference recording, and (3) summarising the correspondence as a scalar affinity for each pair of parcels. Additional mathematical notation and parameter values are provided in Table S1.

##### 1. Sign-sensitive covariance

The ordinary, zero-lag covariance between parcels carries little information about their signs, as the symmetric orthogonalisation applied during parcellation to reduce signal leakage drives these covariances close to zero (Section 2.3.4; Colclough et al., 2015). In contrast, covariances at non-zero time lags survive orthogonalisation. We therefore use the time-delay-embedded (TDE) covariance, following the pipeline described in van Es et al. (2025). Specifically, each parcel time course is represented by *E* time-shifted copies (embeddings), producing an embedded signal of dimension *D* = *nE*, with each channel z-scored over time. The resulting covariance matrix **C**_*s*_ ∈ *ℝ*^*D*×*D*^ comprises an *E × E* block for each pair of parcels. Each cross-parcel block captures covariances across a range of relative time lags (Table S1), providing multiple, albeit correlated, measurements of the same relative sign.

Flipping the sign of parcel *i* inverts all cross-parcel blocks involving that parcel, while leaving the remaining blocks unchanged. To formalise this, we index the rows and columns of **C**_*s*_ by *a, b* ∈ {1, … , *D*}, ordered by parcel, such that embedded dimension *a* corresponds to parcel *p*(*a*) = ⌈*a/E*⌉. Applying a sign assignment **f** transforms each covariance entry according to *C*_*ab*_ ↦ *f*_*p*(*a*)_*f*_*p*(*b*)_ *C*_*ab*_. Consequently, within-parcel blocks remain unchanged, whereas the cross-parcel block associated with parcels *i* and *j* is inverted whenever *f*_*i*_*f*_*j*_ = −1.

It is important to note here that because parcel signs are arbitrary across sessions, corresponding cross-parcel covariance blocks may exhibit opposite polarities, leading to cancellation when averaged across sessions (Fig. 1b). This clearly highlights the importance of consistent sign alignment for reliable group-level analyses.

##### 2. Comparison with a template

A covariance matrix alone cannot determine which parcels require sign correction; this information can only be inferred through comparison with a reference whose signs are held fixed. Following the existing pipeline, we compare the covariance matrix **C**_*s*_ of each recording session with that of a template recording, **T** (selected as described in Section 2.4). The underlying principle is that, when parcels *i* and *j* have the same relative sign in the session as in the template, their corresponding cross-parcel covariance blocks exhibit similar patterns. Conversely, when their relative signs differ, the block in **C**_*s*_ resembles a sign-inverted version of the corresponding block in **T**.

##### 3. Affinity matrix

To quantify this comparison, we multiply the corresponding entries of the two blocks and sum the products over a set of entries *S* = {(*a, b*) : *b* ≥*a* + *E*} . To see why this sum measures the relative sign, suppose the recording differs from the template only by the signs **f** that correct it and by session-specific deviations, such that each cross-parcel entry can be written as *C*_*ab*_ = *f*_*p*(*a*)_*f*_*p*(*b*)_ *T*_*ab*_ + *ε*_*ab*_. Here, *ε*_*ab*_ collects everything that sign flips cannot explain, including genuine differences in covariance between the recording and the template and estimation error from finite data. Then

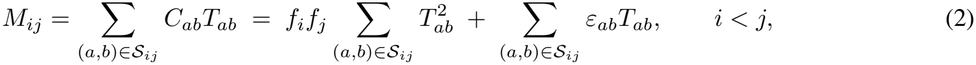

with *M*_*ji*_ = *M*_*ij*_ and *M*_*ii*_ = 0. The first term is the relative sign *f*_*i*_*f*_*j*_, scaled by how strongly parcels *i* and *j* are coupled in the template; the second term is noise. Provided the coupling dominates the noise, *M*_*ij*_ is positive when parcels *i* and *j* already have the same relative sign as in the template and negative when one of them should be flipped. We call **M** the *affinity matrix* (Fig. 1c; Algorithm S1). It has exactly the form of the pairwise evidence **W** in Section 2.1.1, and substituting **W** = **M** into Equation 1 gives the sign assignment that best aligns the recording with the template,

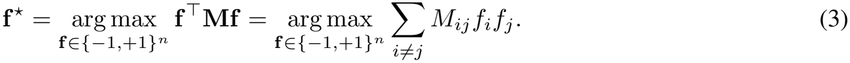

Therefore, with the *n* parcels as the items to be synchronised, **f** as their sign assignments, and **M** as the pairwise affinity matrix, sign-flipping can be formulated as an instance of ℤ_2_ synchronisation.

#### 2.1.3. Objective function

The existing random search method does not explicitly construct **M**. For every candidate assignment, it flips the session covariance and computes the Pearson correlation with the corresponding template over a set of entries *S*,

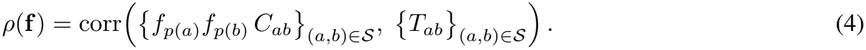

The set *S* contains only entries that relate two different parcels, since within-parcel entries are invariant to sign-flipping. Accordingly, *S*_*ij*_ in Equation 2 denotes the entries of *S* in the block of parcels *i* and *j* (Supplementary Section S2).

In essence, the correlation *ρ* and the affinity **M** measure the same quantity. Because all entries in the (*i, j*) block are multiplied by *f*_*i*_*f*_*j*_, the product between the flipped session covariance and template covariance is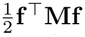. Pearson correlation additionally mean-centres and normalises the entries, but in our data these adjustments changed very little as **f** varied (Supplementary Section S2). Consequently, maximising **f** ^⊤^**Mf** yields the same or nearly the same assignment as maximising *ρ*. The proposed methods therefore optimise the structured affinity objective and subsequently refine the resulting assignment directly against *ρ*, ensuring that all methods, including random search, are ultimately evaluated using the same correlation objective. Throughout, the global sign is fixed by requiring ∑ _*i*_ *f*_*i*_ ≥0, as the covariance-based sign-flipping determines parcel signs only relative to the template.

### 2.2 Sign-flipping methods

#### 2.2.1 Random search

The random search method was introduced in Vidaurre et al. (2016, 2018). It optimises the correlation *ρ* by trial and error. Starting from the unflipped recording, it repeatedly proposes flipping a small, randomly chosen set of parcels and accepts the change only if the recomputed *ρ* increases. Because the search can become trapped in an assignment for which no proposed random change brings an improvement, it is restarted several times, and only the best result is retained. Although fixing a seed can make the procedure reproducible, randomness is intrinsic to the procedure, and different seeds can converge to assignments of different quality. As an accept-if-improves procedure, the search provides no guarantee of optimality. The full procedure is detailed in Algorithm S2.

#### 2.2.2 Overview of the proposed methods

The three proposed methods (Fig. 1c) share a common three-step structure and differ only in the second step.

1. *Build the evidence*. The session and template covariances are condensed into the affinity **M** of Equation 2, an *n × n* matrix that encodes evidence about the relative sign of every pair of parcels.
2. *Solve the* ℤ_2_ *synchronisation problem approximately*. Finding the exact maximiser of **f** ^⊤^**Mf** over all 2^*n*^ assignments is impractical. Hence, each method relaxes the discrete problem into a form that can be solved efficiently and then maps the solution back to signs. Spectral synchronisation (Section 2.2.3) allows the signs to take continuous values, the SDP relaxation (Section 2.2.4) represents each parcel by a direction in a higher-dimensional space, and belief propagation (Section 2.2.5) estimates the probability of each sign. Because these methods operate on the *n ×n* matrix **M** rather than the *D ×D* covariance, their computational cost does not depend on the dimension *D*.
3. *Refine the result against the correlation*. The candidate from step 2 may not be optimal under *ρ* for two reasons: the relaxations are approximate, and *ρ* differs slightly from **f** ^⊤^**Mf** (Section 2.1.3). Each method therefore concludes with a greedy refinement that evaluates each possible single-parcel flip, applies the flip that yields the largest increase in *ρ*, and repeats until no single flip improves *ρ*. This refinement is not applied to the random search method because it already operates directly on the exact metric.

##### Method details

All hyperparameters of the four methods are listed in Table S1. For spectral synchronisation, SDP and BP, we use the default settings of the standalone package and `osl-ephys` implementation. For random search, the number of iterations was increased from the default of 2,500 to 5,000 to provide the baseline with a larger search budget. The same settings were used across all three datasets, without dataset- or method-specific tuning. The default iteration caps and restart/sample counts for SDP and BP were set sufficiently high so that, empirically, the algorithms terminate by convergence rather than by reaching these limits. The following sections describe each method at the conceptual and formal level needed to understand its operation, while further mathematical details are provided in the Supplementary Material to maintain the flow of the main text.

#### 2.2.3 Spectral synchronisation

Spectral synchronisation relaxes the requirement that each sign be exactly +1 or −1, allowing it instead to take any real value subject to a fixed overall length of the assignment vector **f** . Under this relaxation, the optimal solution is given by the leading eigenvector of **M**, which maximises the objective **f** ^⊤^**Mf** subject to the length constraint. A discrete assignment is then obtained from its signs: parcels with positive entries are placed in one sign group and those with negative entries in the other (Singer, 2011).

Formally, the constraint **f** ∈{−1, +1}^*n*^ is replaced by **f** ∈ *ℝ*^*n*^ with ∥**f** ∥^2^ = *n*. The maximum of **f** ^⊤^**Mf** over this set is *nλ*_max_(**M**) and is attained by a leading eigenvector **v**_1_ of **M**. Taking the signs of this eigenvector gives the candidate assignment **f** = sign(**v**_1_), which is then refined (Algorithm S3). The method requires a single *O*(*n*^3^) eigendecomposition and is deterministic, drawing no random numbers and returning the same result across repeated runs. It is a looser relaxation^3^ than the SDP relaxation described next, and because the candidate assignment depends only on the signs of **v**_1_, parcels whose entries in **v**_1_ are close to zero tend to be more sensitive to small perturbations and may result in less reliable sign assignments.

#### 2.2.4 Semidefinite programming relaxation

The semidefinite programming (SDP) relaxation replaces each sign with a unit vector, which represents a direction in a *k*-dimensional space, and quantifies the agreement between two parcels through the inner product of their corresponding vectors. An exact sign assignment is the special case in which all vectors lie along a single line, pointing one way or the other. Allowing the vectors to span multiple dimensions relaxes the discrete optimisation problem into a convex one that can be solved reliably. The resulting vectors are then converted back into signs by cutting the space with a random hyperplane and assigning parcels on the same side of the plane the same sign. Repeating this procedure over multiple random hyperplanes and retaining the best resulting assignment constitute the standard random-hyperplane rounding scheme (Goemans and Williamson, 1995).

Formally, defining **X** = **ff** ^⊤^ makes the discrete problem equivalent to maximising ⟨**M, X**⟩ over positive semidefinite matrices of rank one with unit diagonal. Dropping only the rank-one constraint gives the convex problem

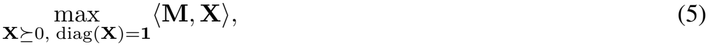

whose optimal value is an upper bound on the discrete optimum that is at least as tight as, and in general tighter than, that of spectral synchronisation. Writing **X** = **VV**^⊤^, where the rows **v**_*i*_ ∈ *ℝ*^*k*^ of **V** are the unit vectors described above, we solve Equation 5 using the mixing method (Wang et al., 2017; Burer and Monteiro, 2003), which iteratively updates each **v**_*i*_ to the normalised weighted sum∑ _*j≠i*_ *M*_*ij*_**v**_*j*_, corresponding to the best direction for parcel *i* given the current directions of all other parcels. We use *k* = 10 dimensions, which is sufficient in practice for this procedure to reach the optimum of the convex problem (Supplementary Section S1.4), and keep the best solution across *R*_*s*_ restarts from randomly initialised vectors.

To recover a discrete sign assignment, the random-hyperplane rounding draws *G* random directions **r** and, for each draw, constructs **f** = sign(**Vr**). Among these candidate assignments, we retain the one that maximises **f** ^⊤^**Mf** and subsequently apply the greedy refinement (Algorithm S4). The computational cost is determined by *n* and the numbers of mixing iterations, restarts, and rounding draws. Both the initial vectors and the random rounding directions are generated using a fixed random seed to ensure reproducibility.

#### 2.2.5 Loopy belief propagation

Belief propagation (BP) adopts a natural statistical-physics formulation of the problem. The signs are treated as interacting spins whose couplings are given by **M**, and the goal is to estimate, for each parcel, the probability that its sign is +1 or − 1. BP achieves this through iterative message passing: at each iteration, every parcel sends a message to every other parcel indicating which sign it favours, conditional on their pairwise coupling and on the messages it has received from all remaining parcels. When the messages stop changing, the sign of each parcel is determined from its resulting belief, which aggregates the incoming messages (Pearl, 1988; Yedidia et al., 2005; Mézard and Montanari, 2009).

Formally, BP approximates the marginal distribution of each sign under the Ising model

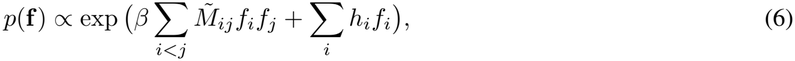

where 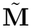 is **M** rescaled so that its largest entry has unit magnitude, *β* is an inverse temperature controlling the strength of the pairwise couplings, and *h*_*i*_ is a small deterministic field introduced to break the symmetry between **f** and − **f** . As *β* increases, the distribution becomes increasingly concentrated on sign assignments with large values of **f** ^⊤^**Mf** ; consequently, selecting the most probable sign of each parcel approximates the solution of Equation 1.

Messages are initialised at zero and updated, with damping, for all pairs of parcels until either the maximum change between successive iterations falls below a prescribed tolerance or the iteration limit is reached. The sign of each parcel is then obtained from its final belief and passed to the refinement procedure (Algorithm S5). Each iteration has computational complexity *O* (*n*^2^), and the method is deterministic. While BP yields exact marginals on acyclic graphs, in the present setting, every parcel is coupled to every other parcel, producing a densely *loopy* graph. The resulting marginals are thus approximate, and convergence is not guaranteed. In practice, damping and the finite iteration cap are used to improve numerical stability and limit non-convergent behaviour.

### 2.3 Datasets

In this study, we used three publicly available datasets chosen to span modality (MEG and EEG), cognitive state (rest and task), and acquisition sites. Cam-CAN was the primary dataset used for evaluating the sign-flipping methods, while LEMON and Wakeman-Henson were mainly used as reproducibility datasets to test the reliability of these algorithms. All datasets were preprocessed, source-reconstructed, and parcellated with the `osl-ephys` toolbox (van Es et al., 2025).

#### 2.3.1 Participants and recordings

##### Cam-CAN

The Cambridge Centre for Ageing and Neuroscience (Cam-CAN) dataset (Shafto et al., 2014; Taylor et al., 2017) comprises eyes-closed resting-state MEG recordings acquired using a 306-channel Elekta Neuromag VectorView system (102 magnetometers and 204 planar gradiometers) at a sampling frequency of 1 kHz, together with electrooculography (EOG), electrocardiography (ECG), and T1-weighted structural MRI (sMRI). We included 96 participants (aged 20-80 years; 52 female, 44 male), each with approximately 8 min 40 s of the scan. The dataset is identical to that used in Cho et al. (2024).

##### LEMON

The Leipzig Study for Mind-Body-Emotion Interactions (LEMON) dataset (Babayan et al., 2019) comprises resting-state EEG recordings acquired using a 62-channel ActiCAP system (61 EEG electrodes referenced to FCz and one vertical EOG channel; a horizontal EOG channel was derived as F7 − F8) at a sampling frequency of 2,500 Hz. Recordings lasted 16 min and consisted of alternating 1-min eyes-closed and eyes-open blocks. An MP2RAGE T1-weighted sMRI was also acquired for each participant. We included all 125 participants with usable EEG and sMRI data following quality control (aged 20–80 years; 35 female, 90 male).

##### Wakeman-Henson

The Wakeman-Henson dataset (Wakeman and Henson, 2015) comprises task MEG recordings acquired using a 306-channel Elekta Neuromag VectorView system at a sampling frequency of 1 kHz, together with EOG and ECG. We included 19 participants (aged 23–37 years; 8 female, 11 male), each of whom completed six runs of an approximately 7.5 min scan. During each run, famous, unfamiliar, and scrambled faces were presented, and participants judged the symmetry of each stimulus via button press.

#### 2.3.2 Preprocessing

Raw MEG recordings were first processed with temporal signal-space separation (tSSS; Taulu and Simola, 2006) during data collection. All datasets were band-pass filtered between 0.5 and 125 Hz using a fifth-order Butterworth filter, notch filtered at 50 and 100 Hz (with an additional notch filter at 88 Hz for Cam-CAN to remove a spike artefact), and downsampled to 250 Hz. Noisy time segments and channels were automatically detected using the generalised extreme Studentised deviate procedure (Rosner, 1983). For the MEG datasets, this procedure was applied separately to magnetometers and gradiometers^4^; for LEMON, additional bad channels were manually identified after visual inspection. The data were then decomposed using independent component analysis (FastICA; Hyvarinen, 1999) into 64 (Cam-CAN), 52 (LEMON) and 40 (Wakeman-Henson) components, and those correlated with EOG (all datasets) or ECG (MEG datasets) channels were removed. Finally, bad channels were interpolated using spherical-spline interpolation (Perrin et al., 1989), ensuring that all recordings within each dataset have the same dimensionality.

#### 2.3.3 Source reconstruction

The preprocessed sensor-level data were co-registered to each participant’s sMRI using the digitised head shape and fiducial points^5^. The scalp, inner-skull, and brain surfaces were extracted with FSL BET (Smith, 2002). A single-layer (scalp) boundary-element head model was used for the MEG datasets, whereas a three-layer model was used for LEMON. Prior to source reconstruction, the preprocessed data were band-pass filtered between 1 and 45 Hz. Source activity was then reconstructed onto an 8-mm isotropic grid using a unit-noise-gain-invariant linearly constrained minimum variance (LCMV) beamformer (Van Veen and Buckley, 1988; Van Veen et al., 1997). The data-covariance rank was set to 50 for Cam-CAN and LEMON and to 60 for Wakeman-Henson, and the source orientation at each grid point was determined in a data-driven manner as the direction of maximal power.

#### 2.3.4 Source parcellation

Voxel-wise time courses were parcellated into 38 regions using the fMRI-derived parcellation of Colclough et al. (2015), with each parcel represented by the first principal component of its constituent voxels, weighted by the parcel’s spatial map. Spatial leakage between parcels was subsequently reduced using symmetric multivariate orthogonalisation (Colclough et al., 2015). The data-driven selection of source orientation during source reconstruction and principal-component-based parcellation are the two steps that render the sign of each parcel time course arbitrary (Section 1). The resulting parcel time courses, before any sign correction, served as the common input to all four sign-flipping methods.

Because PCA is performed separately for each session and is invariant to the signs of individual dipoles, the sign ambiguity of the dipoles does not affect parcellation. However, as each session-specific PCA solution is defined only up to a sign, it introduces a further ambiguity across sessions that must be resolved through sign flipping. Indeed, it is precisely because of the sign ambiguity of the dipoles that each parcel is represented by its first principal component rather than by the average of its voxel time courses.

Similarly, symmetric orthogonalisation is performed independently for each session and is unaffected by the arbitrary signs of the parcel time courses. However, unlike parcellation, orthogonalisation alters the covariance structure on which the sign-flipping methods rely. Because these methods evaluate sign alignment through correlations between covariance matrices, covariances computed before orthogonalisation would reflect spurious connectivity arising from spatial leakage. By suppressing leakage-related activity at zero and short time lags, orthogonalisation reduces this influence on sign alignment, particularly when the extent of spatial leakage differs across sessions. Performing orthogonalisation before sign flipping therefore ensures that signs are aligned using the same leakage-corrected data employed in subsequent analyses.

### 2.4 Application of the sign-flipping methods

All four methods are implemented in our new toolbox `osl-signflip` (version 0.1.0; see Data & Code Availability). Within each dataset, all methods were applied to the same parcel time courses, ensuring that any differences between methods in downstream analyses are attributable to the sign assignments alone.

The template recording was selected automatically using the same procedure for all methods. For each pair of recordings, we computed the Pearson correlation between the absolute values of their TDE covariances over *S*. Because this similarity measure is invariant to sign, template selection was independent of any sign assignments. The recording with the median summed similarity to all other sessions was selected as the template. The template was excluded from the calculation of sign-flipping metrics, as it is trivially aligned with itself, but was retained in downstream static and dynamic analyses (Section 2.5). This resulted in 95, 124, and 113 sessions for the sign-flipping comparisons in Cam-CAN, LEMON, and Wakeman-Henson, respectively.

During sign-flipping, covariances were computed from the full parcel time course of each recording session after TDE and z-scoring, excluding annotated bad segments. Each recording was compared to the template independently, with recording sessions processed in parallel and the random seed fixed for methods involving stochastic initialisation. The hyperparameters for each sign-flipping method are reported in Table S1 and were held constant across all datasets. Before sign-flipping, the mean correlation with the template was 0.044 for Cam-CAN, 0.003 for LEMON, and 0.092 for Wakeman-Henson, indicating that the alignment observed after sign-flipping was driven predominantly by the sign corrections.

### 2.5 Analysis and evaluation

We compared the four methods on the quality of their solutions, agreement between their sign assignments, computational cost, and their stability across random seeds. Having established their sign-flipping performance, we then assessed whether the choice of method alters static and dynamic network features extracted from the data, examining its impact on the downstream neuroimaging analyses.

#### 2.5.1 Sign-flipping performance

We first examined whether the proposed methods achieved the objective optimised by sign-flipping at least as effectively as random search. Because all four methods seek to maximise the same correlation *ρ* (Equation 4), the value attained for each recording provides a direct and common measure of solution quality. Specifically, for each recording and method, sign-flipping performance was quantified as the after-flip Pearson correlation 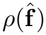 between the recording’s TDE covariance, after applying the estimated sign assignment, and the template covariance. For reference, we also computed the before-flip correlation, which is identical across methods by construction; this equivalence was verified numerically for every recording.

We summarised the distribution of sign-flipping performance across sessions for each method. To assess whether performance varied similarly across recordings for the different methods, we also displayed the session-wise values for all four methods, with recordings ordered according to their SDP performance. Because each recording was processed by all four methods, between-method comparisons were performed on a paired basis. For each recording and each method other than SDP, we calculated the paired difference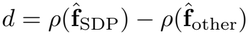. SDP was used as the reference method because it attained the highest performance values overall. We summarised these paired differences using their median and the SDP win rate, defined as the percentage of recordings for which *d >* 0, and assessed their statistical significance using the tests described in Section 2.6. Finally, to ascertain whether the relative performance of the four methods was consistent across datasets, we compared their sign-flipping performance across Cam-CAN, LEMON, and Wakeman-Henson.

#### 2.5.2 Flip-decision agreement

Similar values of *ρ* do not necessarily imply similar sign assignments, as two methods may achieve comparable alignment score while assigning different signs to individual parcels. Because these sign assignments, rather than the resulting values of *ρ*, determine the data used in downstream analyses, we directly compared the parcel-wise sign assignments across methods.

For each recording, the applied flip vector was recovered exactly from the saved data as

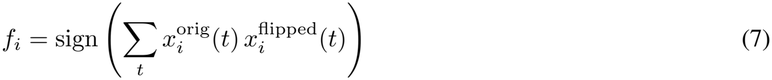

for each parcel *i*, where 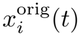 and 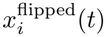 are the time courses of parcel *i* before and after sign-flipping. Because a sign assignment and its global negation are equivalent, all comparisons were performed up to a global sign. We quantified agreement using three complementary measures:

##### Pairwise flip-decision agreement

For a given pair of methods and recording, let *q* denote the fraction of the *n* parcels assigned the same sign by both methods. Pairwise agreement was defined as max(*q*, 1 − *q*), making the measure invariant to a global sign change in either assignment. It ranges from 0.5 (minimum agreement up to a global sign) to 1 (identical assignments up to a global sign). Agreement was averaged across recordings to obtain a 4 *×* 4 pairwise agreement matrix.

##### Per-parcel disagreement rate

For each recording, the sign assignment from each method was first globally aligned to that of the SDP by multiplying it by −1 when fewer than half of its parcel-wise signs agreed with those of SDP. Following this alignment, a parcel was classified as a disagreement for a given recording if the four methods did not all assign it the same sign. The disagreement rate for each parcel was then defined as the fraction of recording sessions in which such a disagreement occurred. This measure identifies parcels for which sign assignments are less consistent across methods.

##### Agreement with the consensus

Using the globally aligned assignments, a consensus sign was defined separately for each parcel and recording as the majority sign across the four methods, with ties (two methods against the other two) resolved as +1. For each method and session, agreement with the consensus was quantified as the fraction of parcels for which the method’s assignment matched the consensus sign. We then plotted the distribution of this agreement across recordings.

#### 2.5.3 Computational cost

The practical case for the proposed methods rests on their computational cost relative to the random search. We therefore measured the time required by each method to sign-flip a single recording under identical conditions and complemented these measurements with a hardware-independent estimate of arithmetic operations.

Wall-clock time was measured with the TDE covariances precomputed and held in memory, such that the timings reflected the sign-flipping algorithms rather than data loading or covariance computation. All four methods were benchmarked on the same 20 non-template recordings from each dataset, within the same job and using a single core of an Intel Xeon Gold 6258R processor (2.70 GHz). The process was bound to a single core, and all numerical libraries were restricted to one thread to minimise variability due to parallel scheduling. Each timing was taken as the median of five repetitions following one untimed warm-up run. For the proposed methods requiring greedy refinement, the refinement step was timed separately and added to the runtime of the initial optimisation. For each method, we report the median runtime across recordings together with its interquartile range. Speed-up was defined as the ratio of the median runtime of random search to that of the method and was summarised across datasets using the geometric mean. Because absolute runtimes are hardware dependent, these speed-up ratios provide the primary measure for comparing computational performance.

As a hardware-independent complement to the empirical runtime measurements, we also derived an approximate analytic count of floating-point operations (FLOPs) per recording, with each evaluation of the objective function assigned a cost of 2*D*^2^ operations. For iterative methods, FLOP counts were calculated using the maximum permitted number of iterations and therefore represent upper bounds on computational cost. In practice, these methods typically converged in substantially fewer iterations than their specified limits; consequently, the empirical runtime measurements provide a more representative estimate of their computational efficiency.

#### 2.5.4 Seed stability

Random search and SDP involve stochastic components and may therefore produce different solutions depending on the random seed. Although fixing the seed ensures reproducibility across repeated runs, it does not establish whether the solution is robust to the choice of seed. We refer to this latter property as *seed stability*, distinguishing reproducibility under a fixed seed from consistency across different seeds. To quantify seed stability, we repeated sign-flipping for every non-template recording using five different seeds, while holding the covariances and hyperparameters fixed, and computed the standard deviation of *ρ*(**f** ^*⋆*^) across seeds for each recording. The spectral and BP methods are deterministic and were therefore excluded from this analysis.

#### 2.5.5 Static network features

To assess how the choice of sign-flipping method influences static (i.e., time-averaged) network structure, we examined the group-level TDE covariance as a representative static network feature. Because TDE covariance is sensitive to the signs of the parcel time courses, it provides a direct measure of how different sign-flipping methods affect the estimated covariance structure. For each recording, the sign-flipped parcel time courses were time-delay embedded using *E* = 15 lags, as described in Section 2.1.2. Each embedded channel was standardised, after which the *D× D* covariance matrix was computed. For each method, the group covariance was obtained by averaging these covariance matrices across all sessions within a dataset. For comparison, we applied the same procedure to the parcel time courses before sign flipping, which were identical across methods, to obtain the group covariance without sign correction. Similarity between the group covariances obtained with two methods was quantified using the Pearson correlation between their cross-parcel entries, defined as the upper-triangular covariance entries corresponding to pairs of distinct parcels.

#### 2.5.6 Dynamic network features

Next, we examined whether the choice of sign-flipping method affects the conclusions of an analysis requiring consistent signs across recordings. As an independent downstream test, we used the time-delay embedded hidden Markov model (TDE-HMM; Vidaurre et al., 2018), which describes the data as a sequence of recurring brain states characterised by distinct patterns of spectral power and phase coupling between regions. The TDE-HMM is fitted jointly to the signed parcel time courses of all recording sessions, with states shared across sessions. Under this framework, inconsistent signs may distort the states inferred. We trained a separate TDE-HMM on the sign-flipped data from each method and compared the resulting descriptions of network dynamics.

##### Model training

For each dataset, the parcel time courses from all sessions, including the template, were time-delay embedded with 15 lags, reduced to 80 principal components, and standardised. A six-state HMM was trained using `osl-dynamics` (Gohil et al., 2024), with zero-mean multivariate Gaussian observation models with state-specific covariances and a learnable transition probability matrix. Models were trained with a sequence length of 800, batch size of 64, and learning rate of 10^−3^ over 20 epochs using the Adam optimiser (Kingma and Ba, 2014). The best of five initialisations, each trained for two epochs from randomly generated state time courses, was used for model training. To account for variability across training runs, five models were trained in full per method, and the run with the lowest variational free energy was retained for analysis. The random seed depended only on the run number, such that corresponding runs across methods used the same seed. Because HMM state ordering is arbitrary, the states from each method were matched to those from SDP based on the correlation between their state time courses using the Hungarian algorithm (Kuhn, 1955). Further details of the model training and inference procedure are provided in Cho et al. (2024).

##### Agreement between state time courses

For each session, every time point was assigned to its most probable state, and the resulting state time courses were compared between methods using the Dice coefficient (Dice, 1945). For each matched state, the Dice coefficient was defined as 2| *A*∩ *B* | */*(| *A*| + | *B*|), where *A* and *B* are the sets of time points assigned to that state by the two methods, respectively, and | · | denotes the number of time points in a set.

The coefficient ranges from zero (no shared assignments) to one (identical assignments). The resulting values were averaged over all six states, giving equal weight to rare and common states, and then across sessions. We also report the distribution of the Dice coefficient over recording sessions between each method and SDP.

##### State-specific network features

Using the state probabilities from each method, we estimated state-specific power spectra and cross-spectra using the multitaper method (Thomson, 1982) (1–45 Hz, time–half-bandwidth product of 4, seven tapers), averaged over sessions with weights proportional to their recording length. For each state, we derived parcel-wise power as the mean PSD over 1–20 Hz and coherence networks as the mean pairwise coherence over the same frequency range. The similarity between two methods was then quantified as the Pearson correlation between features concatenated across matched states. The canonical networks obtained with SDP are visualised in Figure S5. Further details of the dynamic network feature computation can be found in Cho et al. (2026).

##### State covariances

Prior to fitting an HMM, the time-delay embedded data for each method are reduced using a separately estimated set of principal components. As a result, covariances in the HMM observation model are defined in different principal component spaces, preventing direct comparison across methods. We therefore estimated state covariances in the common space of time-delay embedded parcel time courses. For state *k*, we computed **C**_*k*_ = ∑_*t*_ *γ*_*k*_(*t*)**z**(*t*)**z**(*t*)^⊤^*/* ∑_*t*_ *γ*_*k*_(*t*), where **z**(*t*) denotes the TDE parcel data at time *t, γ*_*k*_(*t*) is the probability of state *k*, and the sums extend over all time points and recordings. Similarity between methods was quantified as the Pearson correlation between the cross-parcel entries of these covariances, concatenated across matched states.

#### Summary statistics of the dynamics

Finally, from each session-wise state time course, we computed three summary statistics that describe the temporal characteristics of the inferred HMM states (Baker et al., 2014; Gohil et al., 2024): (1) fractional occupancy, defined as the fraction of time spent in a state; (2) mean lifetime, the average duration of a state visit; and (3) switching rate, the number of visits to the state per second.

### 2.6 Statistical analysis

All comparisons followed a repeated-measures design, as the same set of recordings was processed by the four methods. Hence, recordings served as matched blocks and method as the within-block factor, with SDP specified as the reference for post-hoc comparisons. We used two-sided non-parametric rank-based tests throughout, with a significance level of 0.05, because the distributions were often bounded and skewed, and paired differences were often small or zero, since different methods frequently reached the same solution.

Differences in the after-flip metric across the four methods were tested using the Friedman test, with Kendall’s coefficient of concordance *W* reported as an effect size^6^. Significant Friedman tests were followed by Wilcoxon signed-rank tests comparing SDP with each of the other three methods using the per-recording differences *d* = *ρ*_SDP_ − *ρ*_other_. The three resulting *p*-values were Holm-corrected within each dataset. Zero differences^7^ were excluded before ranking (Wilcoxon, 1945), and the number of non-zero differences was used as the effective sample size; *p*-values were obtained using the tie-corrected normal approximation. Each comparison was additionally summarised by the median difference, the fraction of recordings for which SDP outperformed the compared method, and the matched-pairs rank-biserial correlation *r* over non-zero differences (Kerby, 2014). Together, these measures indicate whether a difference between methods is consistently observed across recordings or is driven by a smaller subset of recordings for which the methods produce different solutions.

For the per-state TDE-HMM summary statistics, Friedman tests were performed separately for each of the six states, with sessions as blocks, and the resulting *p*-values were Holm-corrected across states. No pairwise post-hoc tests were performed, and session-by-state pairs were not pooled because states within a recording session are not independent observations. As the sample sizes provide sensitivity to small but consistent differences, statistical significance does not necessarily imply a practically meaningful effect. We therefore report each test alongside the largest between-method difference in the corresponding statistic, expressed in its natural units.

## 3 Results

We first assessed how effectively the four methods resolve the sign ambiguity, considering both the quality of the resulting alignment and the consistency of their sign assignments, before comparing their computational efficiency and stability. We then asked whether differences between the methods propagate to the static and dynamic network features derived from the sign-flipped data. Cam-CAN served as the primary dataset, while LEMON and Wakeman-Henson were primarily used to ensure reproducibility and reliability of the methods (see Supplementary Materials). An overall summary of performance and computational cost can be found in Table S2.

### 3.1 The proposed methods achieve comparable sign-flipping performance to random search

To validate the proposed methods, we began by examining whether they optimise the sign-flipping objective at least as effectively as random search. Because all four methods ultimately maximise the same correlation objective *ρ* (see Section S2 in the Supplementary Material), the value attained for each recording provides a direct and common measure of solution quality. On Cam-CAN, all methods achieved similar after-flip correlations (Fig. 2a), with mean *ρ* ranging from 0.162 for spectral synchronisation to 0.170 for SDP, substantially above the before-flip correlation (mean 0.044, median 0.049). Every method increased *ρ* in every session, including the eight sessions whose before-flip correlation was negative. Performance also co-varied closely across recordings, such that sessions that aligned relatively well or poorly with the template under one method tended to do so under the others (Fig. 2b, Fig. S2).

**Figure 2:**
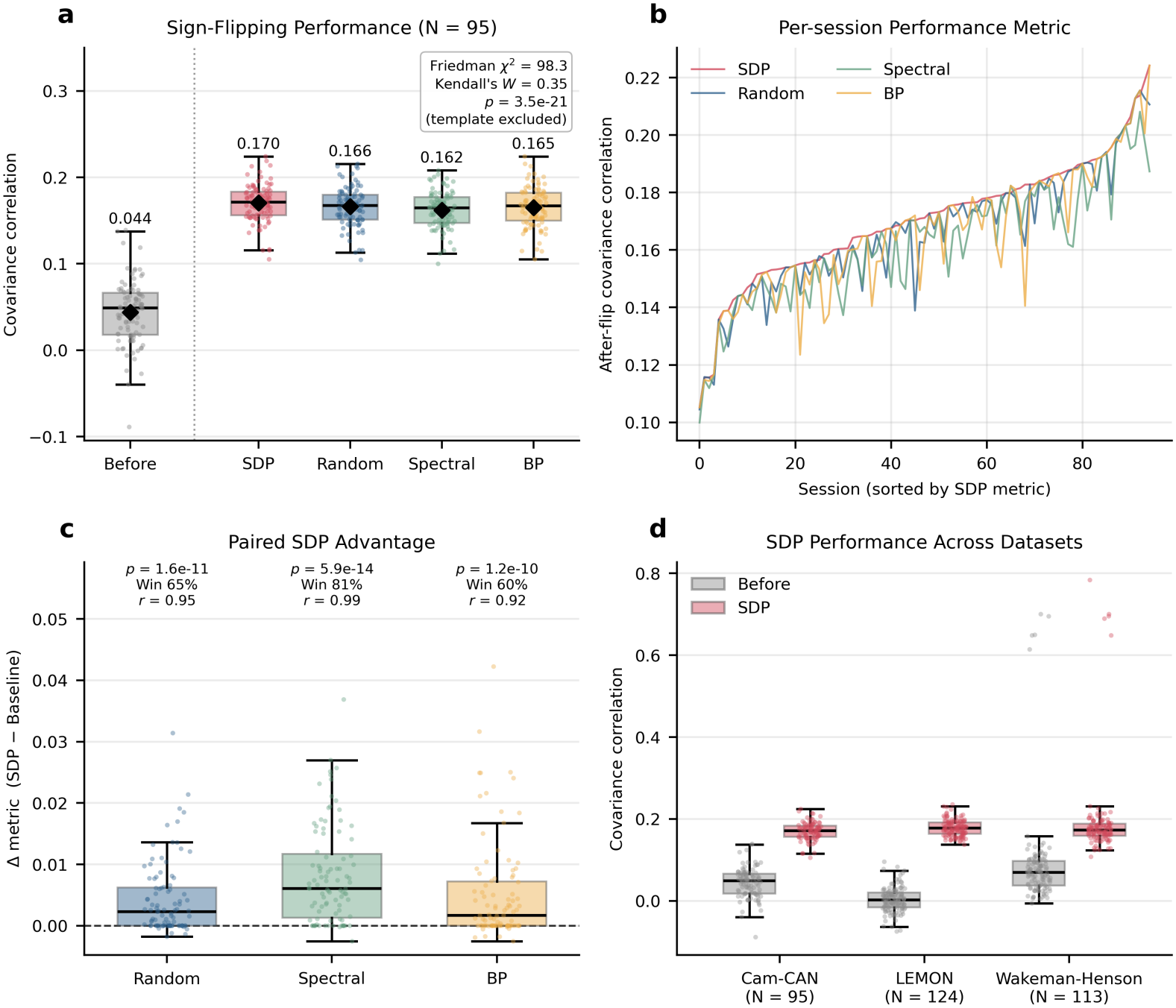
Sign-flipping performance across methods and datasets. Sign-flipping performance on the Cam-CAN dataset (*N* = 95 sessions, template excluded). **(a)** Correlation between each session and the template before (grey; identical for all methods) and after sign-flipping for each method, shown as box plots with individual sessions overlaid as jittered points. The black diamond marks the group mean, whose value is given above each box. Higher values indicate closer agreement with the template. The inset reports the Friedman omnibus test across the four methods, which licenses post-hoc comparisons in (c); the before-flip values are shown for reference and are not included in the test. **(b)** The per-session correlation metric plotted as one line per method, with sessions ordered along the x-axis by their SDP value. **(c)** Paired advantage of SDP as the within-session difference for each of the three other methods, shown as box plots with jittered points and a dashed line at zero (i.e., no difference). Each comparison is annotated with the Holm-corrected Wilcoxon signed-rank *p* value, the SDP win rate (percentage of sessions for which SDP exceeds the other methods), and the matched-pairs rank-biserial effect size *r*. Differences smaller than 10^−10^ (identical solutions up to floating point error) are treated as ties. The large rank-biserial effect sizes in (c) reflect how consistently SDP exceeds each baseline method, whereas the magnitude of the paired differences is small (median 0.002–0.006). **(d)** Per-session metric before (grey) and after sign-flipping with SDP (red) shown separately for the three datasets, confirming that SDP’s quality generalises across modality and to task data. The Wakeman-Henson values above 0.6 correspond to the five runs from the participant who provided the template, which are already strongly correlated with it before sign-flipping.

Despite this overall similarity, the between-method differences were statistically significant. A Friedman test revealed a significant effect of method (*χ*^2^ = 98.3, Kendall’s *W* = 0.35, *p* = 3.5 *×* 10^−21^; Fig. 2a), and post-hoc Wilcoxon signed-rank tests showed that SDP outperformed each of the other methods (Holm-corrected *p* ≤1.2 *×* 10^−10^; Fig. 2c). This advantage was consistent across sessions: SDP exceeded random search, spectral synchronisation, and BP in 65%, 81%, and 60% of the sessions, respectively, while performing worse in only 7%, 2%, and 8%; in the remaining sessions, the paired methods reached the same solution. The corresponding rank-biserial correlations were large (*r* = 0.92–0.99), although the absolute differences were small, with median paired differences of only 0.002–0.006.

The same overall pattern was observed in LEMON and Wakeman-Henson (Fig. S1). In Wakeman-Henson, however, SDP reached the same solution as random search and BP in approximately half of the runs, yielding a median paired difference of zero; its advantage thus arose from the remaining runs, in which it more often attained the higher *ρ*. SDP performance was otherwise similar across the three datasets (Fig. 2d), apart from the five Wakeman-Henson runs from the participant who provided the template, which were already strongly correlated with it before sign-flipping (Fig. S2c).

Overall, the proposed methods matched the performance of random search, with SDP providing a small but consistent improvement in the sign-flipping objective over the other methods.

### 3.2 The methods largely agree on parcel-wise sign assignments

Similar values of *ρ* do not necessarily imply similar sign assignments, as two methods may achieve comparable alignment while flipping different parcels. Because these assignments, rather than *ρ* itself, determine the data passed to downstream analyses, we directly compared the parcel-wise sign decisions across methods (Fig. 3).

**Figure 3:**
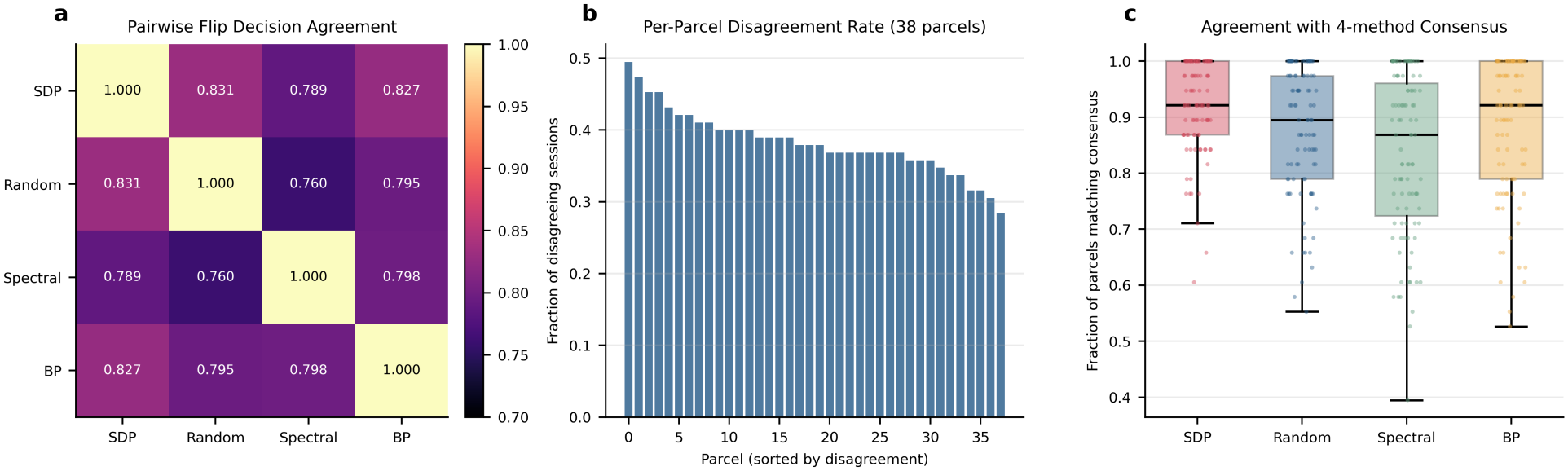
Agreement between methods in parcel-wise sign assignments. Flip-decision agreement on the Cam-CAN dataset. **(a)** Pairwise flip-decision agreement as the fraction of the 38 parcels on which each pair of methods assigns the same sign (averaged across sessions). **(b)** Per-parcel disagreement rate. For each parcel, the fraction of sessions for which the four methods are not unanimous on the flip, sorted in descending order. **(c)** Agreement with four-method majority consensus for each method, shown as box plots with jittered points across sessions.

Consistent with their similar sign-flipping performance, the methods largely agreed on these assignments. On Cam-CAN, mean pairwise agreement ranged from 0.76 to 0.83 (Fig. 3a), with the highest agreement between SDP and random search and the lowest between random search and spectral synchronisation, which also attained the lowest *ρ*. The same overall pattern was observed in LEMON and Wakeman-Henson, although agreement was generally higher in the latter (Fig. S3a, d)^8^. Even under the strict criterion where disagreement by a single method was sufficient to classify a parcel as disputed, no parcel showed disagreement in more than half of the sessions in any dataset (Fig. 3b, Fig. S3b, e). Moreover, each method agreed with the four-method majority consensus for most parcels, with median agreement of at least 0.87 for every method and dataset, and the highest mean agreement was consistently observed for SDP (Fig. 3c, Fig. S3c, f).

Together, these results show that the proposed methods, despite approximating the discrete optimisation problem through either relaxation of its constraints (spectral synchronisation and SDP) or approximate probabilistic inference (BP), produced sign assignments that largely agreed with one another and with those obtained by random search.

### 3.3 The proposed methods are orders of magnitude faster than random search

The practical advantage of the proposed methods depends in part on their computational cost relative to random search. We therefore measured the wall-clock time required to sign-flip a single session on one CPU core and complemented these measurements with an analytic estimate of floating-point operations.

Across all three datasets, the proposed methods were two (SDP) to three (spectral synchronisation and BP) orders of magnitude faster than random search (Fig. 4a). Random search required approximately 72 s per session, compared with 336–549 ms for SDP and 28–37 ms for spectral synchronisation and BP. These values corresponded to average speed-ups across datasets of 163 *×*, 2,583 *×*, and 2,203*×* for SDP, spectral synchronisation, and BP, respectively. The timings include greedy refinement and thus reflect the full computational cost of each method. Analytic FLOP counts showed the same trend (Fig. 4b), despite those for SDP and BP being calculated at their iteration limits and therefore representing upper bounds. Per-dataset runtimes, together with the time and memory complexities of each method, are reported in Table S2. In sum, the proposed methods were substantially less computationally expensive than random search, both empirically and theoretically, while preserving comparable sign-flipping performance.

**Figure 4:**
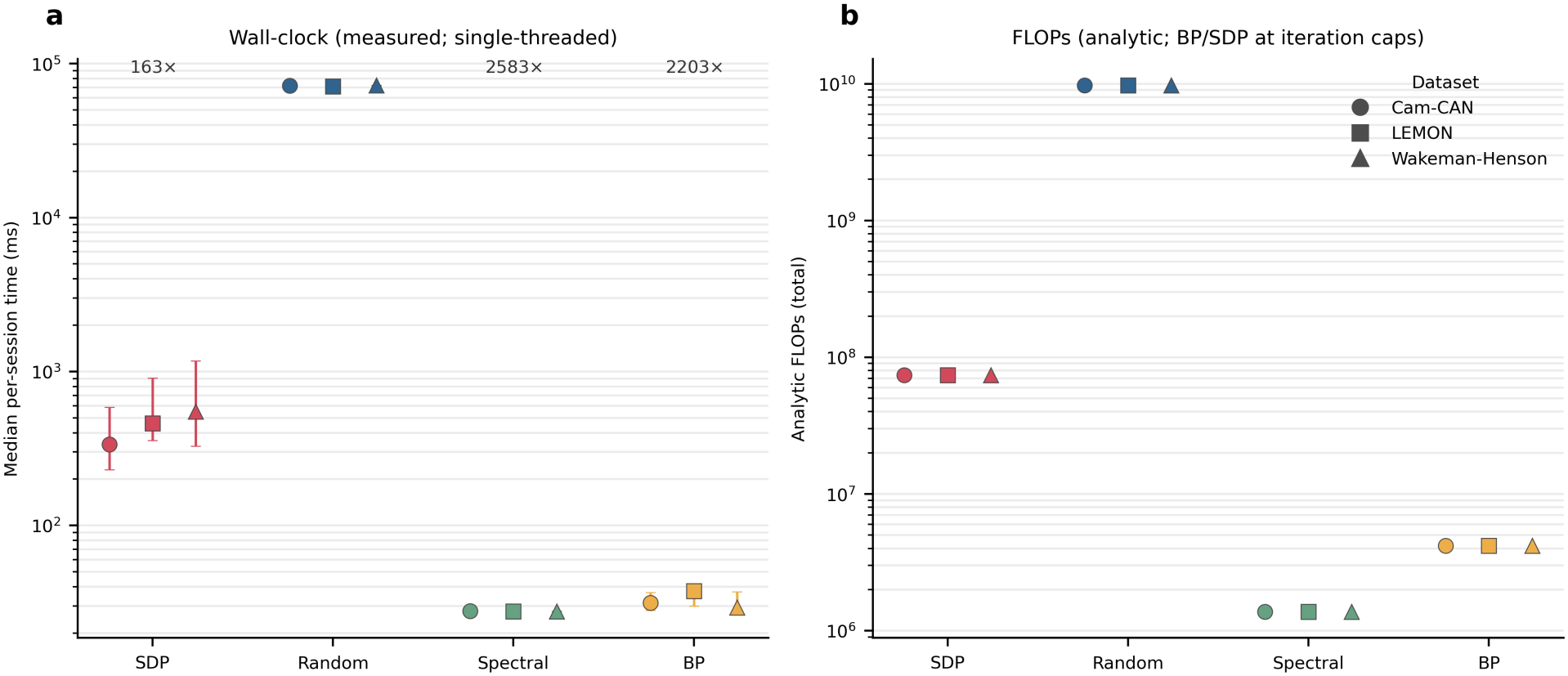
Computational complexity of the original and proposed sign-flipping methods. Per-session computational cost of each method across all three datasets. **(a)** Wall-clock time, measured as the median per-session total run time (ms, log scale), with one marker per dataset coloured by method and error bars denoting the interquartile range across this session sample. Each marker gives the median time for that dataset, and the geometric mean of the per-dataset speed-ups relative to the random search is annotated above each proposed method. Because absolute wall-clock time is hardware-specific, the relative speed-ups provide the primary comparison of computational performance. **(b)** Analytic floating-point operation count (total FLOPs, log scale) in the same layout as (a), with BP and SDP charged at their default iteration caps and therefore representing upper bounds.

#### 3.3.1 SDP is largely insensitive to the random seed, whereas random search is not

Random search and SDP both involve stochastic components, so their solutions may depend on the random seed. Fixing the seed ensures reproducibility across repeated runs but does not establish whether a different seed would yield a different solution. To assess this seed stability, we repeated sign-flipping using five seeds (Fig. S7). SDP was effectively seed-insensitive. The median session-wise standard deviation of *ρ* across seeds was zero in all three datasets, and the metric varied across seeds in only 8–14% of sessions, with a maximum standard deviation of 3.2 *×* 10^−3^. By contrast, random search produced seed-dependent solutions in most sessions, with median standard deviations of 2.5–4.3 *×* 10^−3^, which were comparable in magnitude to SDP’s advantage over random search on Cam-CAN and LEMON (cf. Fig. 2c, Fig. S1c). Thus, although both methods are reproducible when the seed is fixed, SDP was substantially more stable to the choice of seed. Spectral synchronisation and BP are deterministic and were therefore excluded from this analysis.

### 3.4 Static network features are preserved across methods

We next examined whether the choice of sign-flipping method affects time-averaged (static) descriptions of the data by comparing the group-level TDE covariances obtained with each method. Because TDE covariance is sensitive to parcel signs, it provides a useful measure for assessing differences in the sign assignments produced by each method. On Cam-CAN, the group-level TDE covariances obtained with random search and SDP were qualitatively similar and exhibited clearer block structure than the covariance before sign-flipping (Fig. 5a–c). Quantitatively, the similarity between methods in their cross-parcel covariance entries ranged from 0.89 to 0.94 (Fig. 5d) and from 0.93 to 0.97 in LEMON and Wakeman-Henson (Fig. S4). Overall, different sign-flipping methods produced closely comparable sign-dependent covariance structure, preserving consistent static connectivity patterns while revealing a more pronounced spatial structure than before sign-flipping.

**Figure 5:**
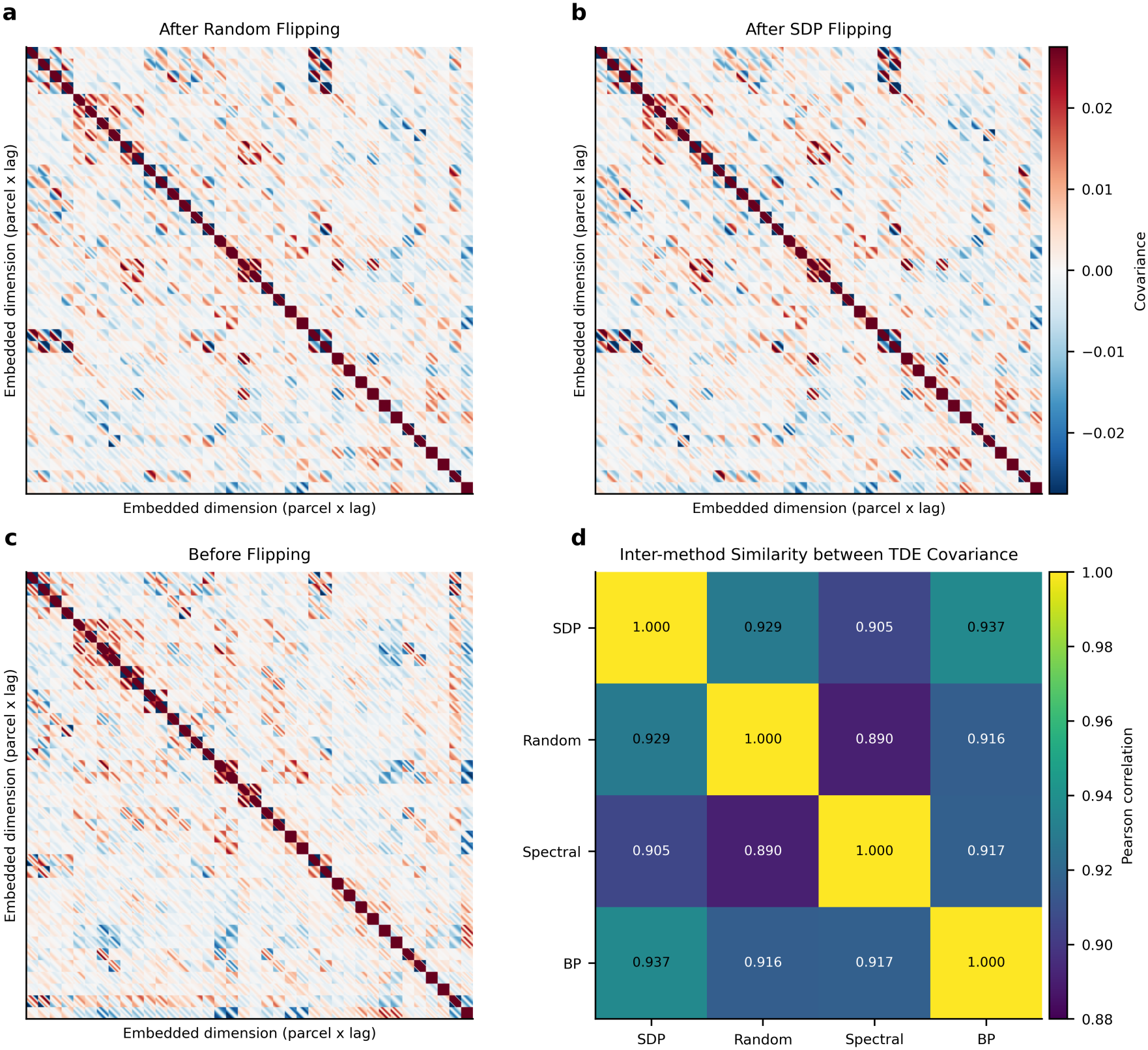
Consistency of sign-sensitive TDE covariance across methods. Group-level TDE covariance matrix on Cam-CAN (*N* = 96 sessions, template included), displayed as a heatmap with the parcel *×* lag block structure **(a)** after random sign-flipping, **(b)** after SDP sign-flipping, and **(c)** before any flipping. All three matrices share the same symmetric colour scale, shown in (b). **(d)** Between-method similarity of the group TDE covariance (Pearson correlation computed over cross-parcel entries only). Note that only the off-block diagonal (cross-parcel) entries carry sign information; the within-parcel auto-covariance blocks are sign-invariant and therefore masked out.

### 3.5 Dynamic network features are preserved across methods

Finally, we asked whether the choice of sign-flipping method affects the conclusions of an analysis that requires consistent signs across recordings. To test this, we used the TDE-HMM, which was fitted jointly to the signed parcel time courses of all sessions with states shared across them, such that inconsistent signs may distort the inferred state structure. A separate six-state model was trained on the data sign-flipped by each method, and the resulting states were matched to those obtained with SDP.

On Cam-CAN, the inferred dynamics were largely unaffected by the choice of sign-flipping method (Fig. 6). State time courses were highly similar across methods, with pairwise Dice coefficients of roughly 0.90–0.91 (Fig. 6a) and per-session Dice coefficients relative to SDP centred around 0.90 (Fig. 6b), indicating that approximately 90% of time points were assigned to the same state. State-specific TDE covariances were also similar across methods (correlations of 0.78–0.84; Fig. 6c), with the lowest similarity again observed between random search and spectral synchronisation.

**Figure 6:**
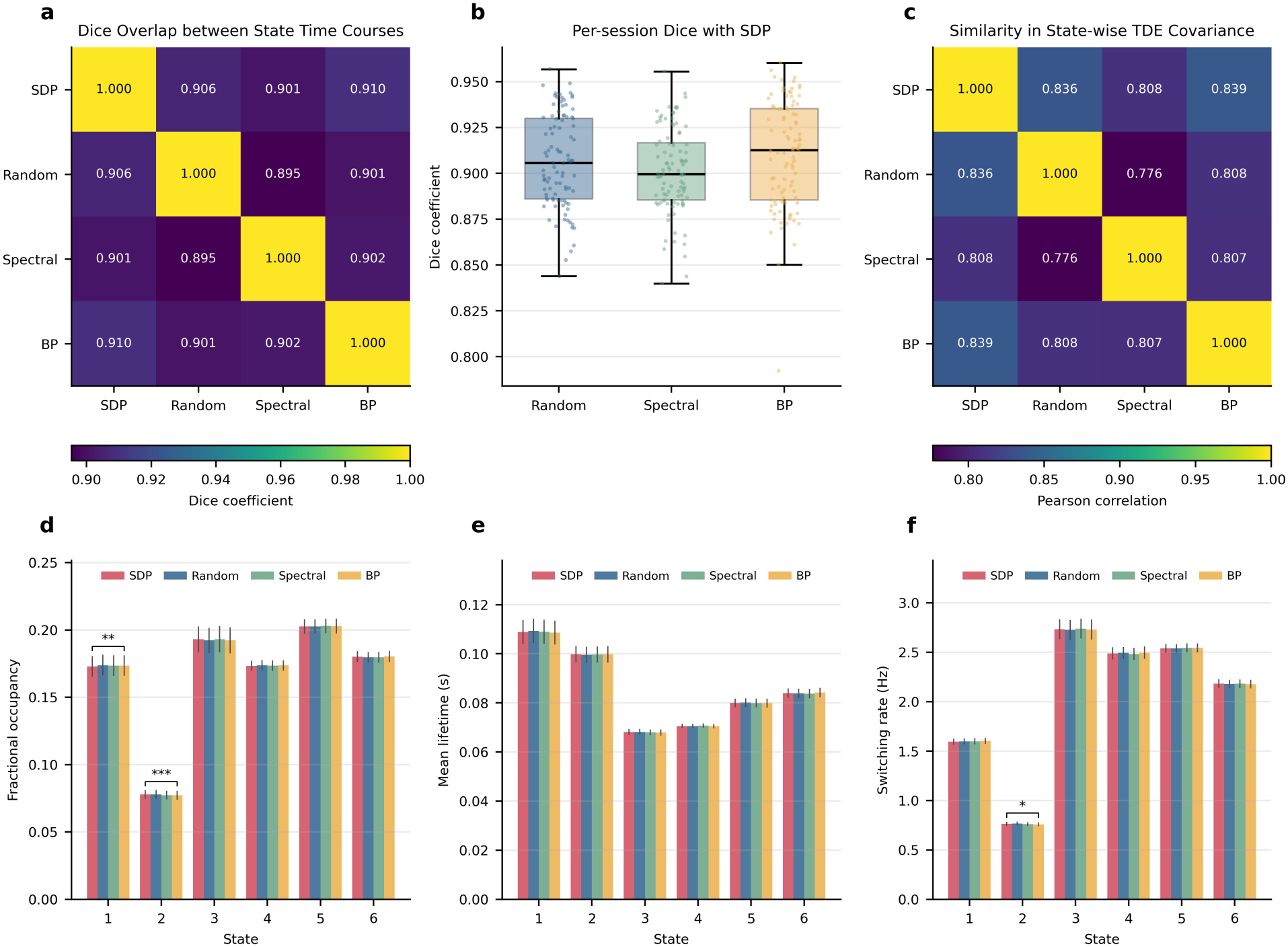
Preservation of downstream brain-network dynamics across methods. Dynamic network features derived from Cam-CAN (*N* = 96 sessions, template included), with the features extracted using TDE-HMM. **(a)** Dice coefficient between the state time courses of each pair of sign-flipping methods, averaged across sessions. **(b)** Per-session Dice coefficient with SDP for each remaining method, shown as box plots with jittered points. **(c)** Between-method similarity (Pearson correlation) of the state-specific TDE covariances, compared over cross-parcel entries concatenated across matched states. **(d–f)** Per-state summary statistics for each of the six states, shown as grouped bars (one bar per method; mean *±* standard error of the mean): (d) fractional occupancy, (e) mean lifetime, and (f) switching rate. For each statistic, a Friedman test was run separately per state with sessions as the matched blocks and Holm-corrected across the six states. States with a significant difference are marked by asterisks (* : *p <* 0.05, ** : *p <* 0.01, * * * : *p <* 0.001, Holm-corrected). These include fractional occupancy in state 1 (*χ*^2^ = 19.3, Kendall’s *W* = 0.07, *p* = 1.2 *×*10^−3^) and state 2 (*χ*^2^ = 51.4, *W* = 0.18, *p* = 2.4 *×*10^−10^) and switching rate in state 2 (*χ*^2^ = 13.7, *W* = 0.05, *p* = 0.020); mean lifetime did not differ significantly in any state.

Summary statistics of the state time courses were likewise highly consistent (Fig. 6d–f). Three of the 18 per-state Friedman tests reached statistical significance (fractional occupancy in states 1 and 2 and switching rate in state 2), but the corresponding between-method differences were all below 1% of the SDP values. More tests reached significance in LEMON and Wakeman-Henson, yet the corresponding deviations remained within 6% of the SDP values and were largest in the least-occupied state. Given the sensitivity of repeated-measures tests to small but consistent shifts at these sample sizes, these effects were statistically detectable but small in practical magnitude.

The inferred states were also neurophysiologically plausible. The six states obtained from the SDP sign-flipped Cam-CAN data exhibited distinct spectral, power, and coherence profiles that replicated the resting-state networks previously reported using random search (Cho et al., 2024) (Fig. S5). The state observation-model covariances were qualitatively comparable across methods (Fig. S6), although their absolute values could not be compared directly because the data for each method were reduced using separately estimated principal components. Across all three datasets, the state-specific PSDs, power maps, coherence networks, and inferred transition probability matrices obtained with the other methods showed high correlation values ≥ 0.999 with those obtained using SDP (Table S3).

In summary, the choice of sign-flipping method did not materially alter the downstream TDE-HMM analysis, as the inferred brain-state dynamics and associated network features were closely reproduced across all four methods.

## 4 Discussion

Analyses that depend on the signed source signal require consistent signs across recordings. These include averaging evoked responses across sessions (Doualot and Achim, 2021; van Es et al., 2025), estimating signed or lagged connectivity (Quinn et al., 2018), and fitting group-level generative models to raw parcel time courses (Vidaurre et al., 2018; Gohil et al., 2022; Cho et al., 2026). Such analyses are increasingly being applied to large pooled datasets, and many computational models are being developed and trained on data at this scale. For instance, foundation models such as MEG-GPT (Huang et al., 2026) and MEG-Mamba (Gohil et al., 2026) have already been pre-trained on source-reconstructed, parcellated MEG data, while large-scale models currently trained on sensor-level MEG and EEG (Jiang et al., 2024; Wang et al., 2025; El Ouahidi et al., 2025; Jayalath and Parker Jones, 2026) would require sign-flipping at a comparable or greater scale if extended to source-space data. At these scales, the computational cost and seed dependence of random search become practical limitations.

In this paper, we showed that these limitations can be addressed by reformulating the problem rather than by engineering a faster search. Recognising dipole sign ambiguity as a ℤ_2_ synchronisation problem reduces a search over 2^*n*^ sign assignments to an *n × n* problem that can be addressed directly using well-studied relaxations and inference algorithms (Section 2.2). Across three datasets, the resulting methods matched or exceeded the sign-flipping performance of random search (Section 3.1) while running approximately 160*×* faster for SDP and more than 2,000*×* faster for spectral synchronisation and BP (Section 3.3). Spectral synchronisation and BP are deterministic, while SDP is largely insensitive to the random seed, demonstrating consistent reliability across datasets (Section 3.3.1). Downstream group-level static TDE covariances and network dynamics were both preserved across methods (Sections 3.4–3.5). More broadly, this illustrates how heuristic procedures in neuroimaging pipelines may conceal well-characterised optimisation problems for which established theory and algorithms can be applied directly. Together with an open implementation in `osl-ephys` and a standalone package, the proposed methods provide a drop-in replacement for random search, with SDP recommended as the default for the reasons discussed below.

### 4.1 Trade-offs between the methods and a recommended default

The proposed methods are fast for a common structural reason. Each condenses the session and template covariances once into the *n× n* affinity matrix **M** at a cost of *O* (*D*^2^), solves the synchronisation problem on **M**, and refines the result using single-parcel flips. Random search, by contrast, recomputes the correlation over the full *D × D* covariance for every proposal, amounting to 15,000 such evaluations per session under our settings (Supplementary Section S1.2). The reputation of SDP for being computationally expensive largely stems from general-purpose interior-point algorithms applied to large problems. The low-rank mixing method used here (Burer and Monteiro, 2003; Wang et al., 2017), however, operates on a 38 *×* 38 matrix and completes in under a second (Table S2).

Beyond this shared advantage, each method offers a distinct trade-off. SDP solves a tighter relaxation than spectral synchronisation. Its mixing method optimises this relaxation by iteratively updating the direction assigned to each parcel from a random initialisation and could, in principle, converge to a stationary point that is not globally optimal. With the rank used here (*k* = 10), however, theory guarantees that, for almost all affinity matrices, any such second-order stationary point is also a global optimum of the relaxed problem (Boumal et al., 2016) (Supplementary Section S1.4).

Different random initialisations should therefore recover the same relaxed optimum, leaving randomness to affect only the rounding to discrete signs and subsequent refinement. Empirically, SDP attained the highest mean *ρ* in every dataset, agreed most closely with the four-method consensus, and was largely insensitive to the random seed. Its costs are a runtime approximately 10–20 times that of the other proposed methods and several hyperparameters (Table S1), although it still requires less than a second per session.

Spectral synchronisation is the simplest and fastest method. It requires a single eigendecomposition, draws no random numbers, and has no hyperparameters beyond those of the shared refinement (Singer, 2011). However, it uses the loosest relaxation, and parcels with near-zero entries in the leading eigenvector are more sensitive to small perturbations (Section 2.2.3). Consistent with this, spectral synchronisation attained the lowest mean *ρ* in all three datasets and the lowest flip-decision agreement with random search, although a looser relaxation need not yield a worse assignment for every session. It is therefore well suited to settings in which speed and determinism matter more than marginal gains in *ρ*, such as analyses involving large numbers of parcels or repeated sign-flipping within an iterative procedure (Section 4.4).

BP is similarly fast and deterministic, achieved performance comparable to random search, and was the proposed method closest to SDP. It formed the most similar pair with SDP in LEMON and Wakeman-Henson and showed the second-highest agreement with the consensus in every dataset (Fig. 3, Fig. S3). Its distinctive theoretical advantage is that it estimates the marginal probability of each parcel’s sign (Yedidia et al., 2005; Mézard and Montanari, 2009). These marginals could be used to identify parcels or sessions whose signs are weakly determined by the data; they are not exposed in the current implementation, but doing so would be a natural extension. Because message passing operates on the edges of the coupling graph, BP may also scale favourably to sparse affinities at finer parcellations. Its main drawbacks are the lack of convergence guarantees on a densely connected loopy graph and the need to set an inverse temperature.

Random search retains one genuine advantage: because it evaluates the objective directly rather than through a surrogate, it can be applied to alignment metrics that do not decompose into pairwise terms. It pays for this generality through substantially greater computational cost and sensitivity to the random seed.

The methods also differ in the reproducibility they offer. Spectral synchronisation and BP are deterministic, whereas random search and SDP are stochastic but reproducible for a fixed seed. Of the latter two, only SDP was also largely insensitive to the choice of seed (Section 3.3.1). This distinction may become increasingly important as sign-flipping is incorporated into pipelines containing other stochastic components, such as neural networks, where additional seed-dependent variability from random search would make it harder to determine the source of variation in downstream results.

Taken together, we recommend SDP as the default for typical use cases because it combines the highest sign-flipping performance with seed stability at sub-second cost. Spectral synchronisation is preferable when speed is paramount or when sign-flipping is embedded within an iterative procedure. BP provides a deterministic alternative that closely matches SDP and would additionally be well suited to identifying weakly determined signs if its marginal probabilities were exposed in the implementation. In general, the proposed methods offer more favourable trade-offs and stronger advantages than random search for the sign-flipping problem considered here.

### 4.2 Practical relevance of the differences between the methods

Although SDP outperformed the other methods statistically, these differences should also be interpreted in terms of their magnitude. In Cam-CAN, SDP exceeded the other methods in 60–81% of sessions and fell below them in only 2–8%, yielding large rank-biserial correlations (*r* = 0.92–0.99). However, the median paired differences were only 0.002–0.006, corresponding to approximately 1–4% of *ρ* (Fig. 2c). These effect sizes therefore reflect how consistently SDP performed better, rather than the magnitude of that advantage. In practical terms, the four methods produced closely comparable solution quality, while the more consequential differences for users lie in their speed and reproducibility.

More importantly, the choice of method did not materially alter the conclusions of the downstream group-level analyses. Static TDE covariances were largely comparable across methods. Group-level state spectra, power maps, coherence networks, and transition probabilities showed correlations of at least 0.999 with those obtained using SDP (Table S3), and the networks obtained with SDP reproduced those previously reported using random search (Cho et al., 2024). Differences were nevertheless apparent at a finer scale. Approximately 10% of time points were assigned to a different state (Fig. 6a,b), and state-specific TDE covariances showed between-method correlations of only 0.78–0.84 in Cam-CAN (Fig. 6c). Studies that rely on session-level state time courses, such as analyses of individual differences, should therefore fix and report the sign-flipping method and, where applicable, its random seed.

The same distinction between statistical and practical significance applies to the summary statistics of the dynamics. Per-state Friedman tests reached significance in 3 of 18 cases in Cam-CAN, 15 of 18 in LEMON, and 6 of 18 in Wakeman-Henson. Yet, the corresponding between-method deviations were below 1% of the SDP values in Cam-CAN and within 6% in the other datasets, with the largest deviations occurring in the least-occupied state (Section 3.5). With approximately one hundred sessions serving as matched blocks, the repeated-measures tests are sensitive to small but systematic shifts, suggesting that these results indicate statistically detectable, rather than meaningful, differences.

#### 4.3 Applicability beyond parcel time courses

Throughout the study, we have focused on parcel time courses, as these are the input to most group-level analyses of signed source data, but nothing in the formulation is specific to parcels. The items to be synchronised can equally be individual dipoles, whether on a volumetric grid, as produced by scalar beamformers, or on a cortical surface mesh when the orientation of each dipole is estimated from the data rather than fixed to the cortical normal (Section 1). In either case, *n* becomes the number of dipoles, and the affinity matrix **M** is computed from the TDE covariances of the dipole time courses in exactly the same way. Evaluating sign-flipping at this level is, however, beyond the scope of the present study.

In practice, applying the methods to every dipole in the brain would rarely be feasible. The main cost lies not in solving the synchronisation problem on **M** but in computing the TDE covariance, whose dimension *D* = *nE* grows with the number of dipoles. With several thousand dipoles, for example *n* = 5,000 and *E* = 15, each session’s covariance matrix would contain more than 5 *×*10^9^ entries (approximately 45 GB in double precision). Dipole-level sign-flipping is therefore better suited to analyses restricted to a small number of locations, for which the methods can be applied directly to the dipole time courses at a cost comparable to that reported here. Where aligning larger sets of dipoles is necessary, spectral synchronisation and BP would be the natural choices, as they are the fastest of the proposed methods and, in the case of BP, may scale favourably to sparse affinities (Section 4.1).

At the other extreme, sign-flipping cannot be performed on a single region in isolation. The affinity matrix is constructed from covariances between pairs of items (i.e., dipoles or parcels), and the covariance within an item is unchanged by a sign flip (Section 2.1.2). With only one region, there are no pairwise terms, and the objective in Equation 3 takes the same value for either sign. A group analysis of a single region may nevertheless be accomplished by determining its sign jointly with other regions, for example across the full parcellation, and then analysing that region alone.

### 4.4 Limitations and future directions

Like the existing pipeline (van Es et al., 2025), all four methods align each recording to a template whose signs are held fixed. The template is therefore a shared prerequisite rather than a component compared in this study, and the after-flip correlations of approximately 0.16–0.20 should be interpreted relative to it. These values reflect agreement with a single reference recording, while genuine inter-individual variability remains. Consistent with this, Wakeman-Henson runs from the participant who provided the template reached correlations of up to 0.78 (Fig. S2c). Because the proposed methods make each alignment inexpensive, the reference itself becomes a natural target for further development. One option is an iteratively refined group template, in which all recordings are aligned, their sign-flipped covariances averaged, and the procedure repeated, in the spirit of generalised Procrustes analysis (Gower, 1975). Another is to dispense with a single template and synchronise the signs of all sessions jointly, using pairwise evidence across recordings. This is closer to the original formulation of Vidaurre et al. (2016, 2018) and becomes more practical given the computational gains provided by the proposed methods, despite the quadratic growth in the number of session pairs.

Second, sign-flipping performance was quantified using *ρ*, which is only a proxy for correct alignment because the true signs of real recordings are unknown. We regard the preservation of downstream features as the more relevant validation from the perspective of users, but simulations with planted signs would provide a complementary test. Such simulations could use recordings generated independently from a known group model, such as a fitted HMM, followed by session-specific sign flips. This would allow direct recovery accuracy to be measured and test whether SDP retains its advantage when the ground truth is known.

Third, because the underlying problem is NP-hard (Barahona, 1982) and the relaxations provide bounds rather than certificates of optimality, SDP should be regarded as the best-performing method tested here rather than as globally optimal. In addition, the greedy refinement terminates at sign assignments that cannot be improved by any single-parcel flip. Larger neighbourhoods, such as multi-parcel moves, tabu search (Glover, 1989), or simulated annealing (Kirkpatrick et al., 1983), may provide better escape from local optima. We would expect the benefit to be largest for spectral synchronisation and BP and smallest for SDP, and in all cases to be limited by how well a single template represents each recording.

Finally, the evaluation was partly restricted to a single 38-parcel parcellation and a six-state TDE-HMM as the downstream model. Other parcellations and sign-sensitive models, including DyNeMo, DyNeStE, and foundation models, would serve as good settings for further evaluation. The framework itself, however, is not tied specifically to TDE covariance: any pairwise evidence about relative signs, such as zero-lag or partial correlations, can define an affinity matrix to which the same methods apply.

## 5 Conclusion

In this paper, we have shown that dipole sign-flipping in M/EEG source reconstruction is an instance of ℤ_2_ synchronisation, and that this reformulation turns a slow stochastic search into a compact optimisation problem. The three proposed methods matched or improved upon the existing random search while running two to three orders of magnitude faster. They were also either deterministic or largely insensitive to the random seed and preserved static and dynamic network features. We recommend SDP as the default, with spectral synchronisation and BP as faster deterministic alternatives suited to specific needs. All methods are available in `osl-ephys` and as a standalone package with tutorials.

## Data and Code Availability

The Cam-CAN (Shafto et al., 2014; Taylor et al., 2017), LEMON (Babayan et al., 2019) and Wakeman-Henson (Wakeman and Henson, 2015) datasets are publicly available through their respective repositories, subject to the access requirements of each dataset. The sign-flipping methods are available as a standalone Python package with accompanying tutorials (https://github.com/OHBA-analysis/osl-signflip); they have also been integrated into the `osl-ephys` and `osl-dynamics` software toolboxes. The standalone package additionally includes the analysis scripts and figure-generation code required to reproduce the results presented in this study.

## Use of Generative Artificial Intelligence Assistance

In preparing this manuscript, the authors used artificial intelligence (AI) tools to assist with language editing, grammar correction, and stylistic refinement of select sections. All changes were reviewed, verified, and edited by the authors. The authors take full responsibility for the accuracy, integrity, and content of the publication.

## Author Contributions

S.C.: Conceptualisation; Methodology; Software; Validation; Formal Analysis; Data Curation; Writing – Original Draft; Writing – Reviewing & Editing; and Visualisation. O.P.J.: Writing – Reviewing & Editing; and Supervision. M.W.W.: Writing – Reviewing & Editing; and Supervision. C.G.: Methodology; Software; Writing – Reviewing & Editing; and Supervision.

## Acknowledgements

This research was supported by the National Institute for Health Research (NIHR) Oxford Health Biomedical Research Centre. SC is supported by the Medical Sciences Graduate School Studentship, funded by the Medical Research Council (MR/W006731/1), the Hertford Claire Clifford Lusardi Scholarship, and the Nuffield Department of Clinical Neurosciences. OPJ is supported by the Medical Research Council (MR/X00757X/1), Royal Society (RG/R1/241267), National Science Foundation (2314493), NFRF (NFRFT-2022-00241), and SSHRC (895-2023-1022). MW is supported by the Wellcome Trust (106183/Z/14/Z, 215573/Z/19/Z), the New Therapeutics in Alzheimer’s Disease (NTAD) study supported by the Medical Research Council, the Dementia Platform UK (RG94383/RG89702) and the NIHR Oxford Health Biomedical Research Centre (NIHR203316). CG is supported by the Wellcome Trust (215573/Z/19/Z). The views expressed are those of the authors and not necessarily those of the NIHR or the UK Department of Health and Social Care.

## Footnotes

1 Here, a further geometric flip may still be required within any region whose vertices lie on opposing sulcal banks.

2 Equivalently, it seeks a partition into two sign groups that cuts as little positive and as much negative evidence as possible, corresponding to a *maximum cut* of the graph with edge weights *−W*_*ij*_ .

3 It is important to note, theoretically, that a tighter relaxation gives a tighter bound, not necessarily a better final assignment. After rounding and refinement, a looser relaxation can still land on an equal or better assignment for a particular recording.

4 Bad-channel detection was not applied in the current version of the Wakeman-Henson dataset.

5 For LEMON, only fiducial points were used during the co-registration step.

6 Independence between blocks holds for Cam-CAN and LEMON, which contain one recording per participant, but not for Wakeman-Henson, which contains six runs per participant. Because the repeated runs in Wakeman-Henson violate between-block independence, its *p*-values may be anti-conservative; this dataset was therefore treated as a consistency check, with primary inference based on Cam-CAN and LEMON.

7 Because two methods that reach the same sign assignment yield values of *ρ* that differ only by floating-point error, paired differences smaller than 10^*−*10^ in absolute value were treated as zero throughout, including when computing the fraction of recordings for which SDP outperformed the compared method and the rank-biserial correlation *r*. Likewise, within-recording values of *ρ* closer than this threshold received tied ranks in the Friedman test.

8 The higher agreement observed in Wakeman-Henson was not driven solely by the multiple runs contributed by the participant whose recording served as the template. After excluding all remaining runs from this participant, pairwise agreement remained 0.82–0.91, compared with 0.83–0.91 when all runs were included.

