## Supplementary Materials for "Fast and reproducible sign-flipping methods for source-level M/EEG parcel time courses"

#### S1 Pseudo-algorithms of the sign-flipping methods

This section presents the pseudo-algorithms for the four sign-flipping methods compared in the main paper. Section S1.1 introduces the mathematical notation and shared subroutines, while Sections S1.2–S1.5 describe the algorithm for each method. Function names shown in parentheses correspond to those used in the implementation.

##### S1.1 Notation and shared functions

Table S1 defines the mathematical notation and hyperparameter values used throughout the paper. The same values were used across all three datasets.

Algorithm S1 outlines four subroutines shared by the sign-flipping algorithms:

- `ApplyFlips`: applies a sign assignment to a covariance matrix;
- `MagnitudeAffinity`: constructs the affinity matrix $\mathbf{M}$;
- `ApplyConvention`: applies a common global sign convention across methods;
- `GreedyRefine`: refines a sign assignment by best-improvement ascent on the exact objective.

**Further details on the greedy refinement.** The greedy refinement evaluates $\rho$ for every possible single-parcel flip at each step and therefore requires an efficient evaluation of the objective. Directly recomputing the correlation from the $D \times D$ flipped covariance would cost $\mathcal{O}(D^2)$ per candidate. Instead, we use the closed-form expression for $\rho$ derived in Section S2, in which the dependence on the sign assignment is captured by two $n \times n$ matrices: the affinity matrix $\mathbf{M}$ and the *session block-sum* matrix $\mathbf{S}$. The entry $S_{ij}$ is the sum of the session covariance entries in $\mathcal{S}$ belonging to the block for parcels $i$ and $j$. The matrix $\mathbf{M}$ determines the agreement with the template in the numerator of the correlation, whereas $\mathbf{S}$ accounts for the flip-dependent mean of the session entries, $\frac{1}{2|\mathcal{S}|}\mathbf{f}^{\top}\mathbf{S}\mathbf{f}$. The matrix $\mathbf{S}$ is used only during refinement and does not enter the relaxations themselves. By maintaining $\mathbf{u} = \mathbf{M}\mathbf{f}$ and $\mathbf{v} = \mathbf{S}\mathbf{f}$, each candidate flip can be evaluated in constant time and an accepted flip applied in $\mathcal{O}(n)$ time. The computational cost of refinement is therefore small relative to the $\mathcal{O}(D^2)$ cost of constructing $\mathbf{M}$ and $\mathbf{S}$.

The refinement performs a local search on the exact objective and therefore relies on the preceding method-specific relaxation to provide a suitable initial sign assignment. At each step, the single-parcel flip producing the largest increase in $\rho$ is accepted if the improvement exceeds the tolerance of $10^{-12}$. The search terminates when no single parcel flip improves the objective or when $n_{\mathrm{refine}} n$ flips have been accepted. Because the best candidate is selected at each step, the result is independent of parcel ordering except in the case of exact ties. After refinement, the global sign convention $\sum_i f_i \geq 0$ is applied. For each recording, we save $\rho(\mathbf{1})$ before sign flipping and $\rho(\mathbf{f}^{\star})$ for the final sign assignment.

Table S1: Mathematical Notation.

| Symbol | Meaning | Value |
| --- | --- | --- |
| *Data and Objectives* | | |
| $n$ | number of parcels | 38 |
| $N$ | number of sessions in a dataset | 96/125/114 |
| $E$ | number of time-delay embeddings | 15 |
| $D$ | dimension of the embedded covariance | 570 |
| $\mathbf{C}, \mathbf{T} \in \mathbb{R}^{D \times D}$ | session and template TDE covariances of standardised data | — |
| $a, b \in \{1, \ldots, D\}$ | row and column indices of the embedded covariance, ordered by parcel | — |
| $p(a) = \lceil a/E \rceil$ | parcel to which embedded dimension $a$ belongs | — |
| $\mathcal{S} = \{(a, b) : b \geq a + E\}$ | entries to be compared (upper triangle excluding a diagonal band of width $E$) | — |
| $\lvert\mathcal{S}\rvert$ | number of compared entries | 154,290 |
| $\mathbf{f} \in \{-1, +1\}^n$ | sign assignment vector (one entry per parcel) | — |
| $\mathbf{f}_E = \mathrm{repeat}(\mathbf{f}, E)$ | sign assignment expanded to the $D$ embedded dimensions | — |
| $\mathbf{C}(\mathbf{f}) = \mathbf{C} \odot (\mathbf{f}_E \mathbf{f}_E^\top)$ | flipped covariance | — |
| $\rho(\mathbf{f}) = \mathrm{corr}(\mathbf{C}(\mathbf{f})_{\mathcal{S}}, \mathbf{T}_{\mathcal{S}})$ | evaluation metric (Pearson correlation over $\mathcal{S}$) | — |
| *Affinity Matrices and Closed Form Metric* | | |
| $\mathbf{M} \in \mathbb{R}^{n \times n}$ | magnitude affinity, $M_{ij} = \sum_{\text{block }(i,j)} C_{ab} T_{ab}$ (symmetric, zero diagonal) | — |
| $\mathbf{S} \in \mathbb{R}^{n \times n}$ | session block sum, $S_{ij} = \sum_{\text{block }(i,j)} C_{ab}$ (used only by the refinement) | — |
| $P(\mathbf{f}) = \frac{1}{2} \mathbf{f}^\top \mathbf{M} \mathbf{f}$ | agreement with the template over $\mathcal{S}$ | — |
| $Q(\mathbf{f}) = \frac{1}{2} \mathbf{f}^\top \mathbf{S} \mathbf{f}$ | sum of the flipped session entries over $\mathcal{S}$ | — |
| $\bar{a}(\mathbf{f}) = Q(\mathbf{f})/\lvert\mathcal{S}\rvert$ | mean of the flipped session entries | — |
| $\bar{t}, \sigma_t$ | mean and standard deviation of the template entries over $\mathcal{S}$ | — |
| $K = \frac{1}{\lvert\mathcal{S}\rvert} \sum_{\mathcal{S}} C_{ab}^2$ | mean square of the session entries (flip-invariant) | — |
| $\mathbf{u} = \mathbf{M}\mathbf{f},\ \mathbf{v} = \mathbf{S}\mathbf{f}$ | running sums used by the greedy refinement | — |
| *Random Search* | | |
| $R_r$ | number of restarts (`n_restarts`) | 3 |
| $I_r$ | proposals per restart (`n_iter`) | 5000 |
| `max_flips` | maximum number of parcels flipped per proposal | 20 |
| *SDP Relaxation* | | |
| $\mathbf{X} \succeq 0$ | positive semidefinite (symmetric, with all eigenvalues non-negative) | — |
| $\mathbf{V} \in \mathbb{R}^{n \times k}$ | low-rank factor, $\mathbf{X} = \mathbf{V}\mathbf{V}^\top$, unit-norm rows $\mathbf{v}_i$ | — |
| $k$ | factorisation rank, $\lceil \sqrt{2n} \rceil + 1$ (`sdp_rank`) | 10 |
| $R_s$ | mixing-method restarts (`sdp_n_restarts`) | 5 |
| $I_s$ | maximum sweeps per restart (`sdp_max_iter`) | 1000 |
| $\tau_{\mathrm{SDP}}$ | tolerance for convergence in mixing-method (`sdp_tol`) | $10^{-8}$ |
| $G$ | Goemans–Williamson hyperplane samples (`gw_samples`) | 500 |
| *Belief Propagation* | | |
| $I_b$ | maximum message-passing iterations (`bp_n_iter`) | 200 |
| $\beta$ | inverse temperature (`beta`) | 2.0 |
| $\lambda$ | damping factor (`damping`) | 0.5 |
| $\epsilon$ | strength of the symmetry-breaking field (`prior_strength`) | $10^{-3}$ |
| $\tau_{\mathrm{BP}}$ | tolerance for convergence in message-passing (`bp_tol`) | $10^{-6}$ |
| $u_{i \to j}$, $b_i$ | cavity messages and beliefs | — |
| *Greedy Refinement* | | |
| $n_{\mathrm{refine}}$ | factor setting the maximum number of accepted single-parcel flips in the greedy refinement to $n_{\mathrm{refine}}\, n$ (i.e., on average $n_{\mathrm{refine}}$ changes per parcel) | 5 |
| $\tau_{\mathrm{ref}}$ | minimum improvement in $\rho$ for a flip to be accepted | $10^{-12}$ |

**Algorithm S1** Shared Subroutines

**function** ApplyFlips$(\mathbf{C}, \mathbf{f})$
  **return** $\mathbf{C} \odot (\mathbf{f}_E \mathbf{f}_E^\top)$, i.e. $C_{ab} \mapsto f_{p(a)} f_{p(b)} C_{ab}$

**function** MagnitudeAffinity$(\mathbf{C}, \mathbf{T})$
  $\mathbf{M} \leftarrow \mathbf{0}_{n \times n}$
**for all** compared entries $(a, b) \in \mathcal{S}$ **do**
    $i \leftarrow p(a),\ j \leftarrow p(b);\quad M_{ij} \leftarrow M_{ij} + C_{ab}\, T_{ab}$
**end for**
  **return** $\mathbf{M} + \mathbf{M}^\top$

**function** ApplyConvention$(\mathbf{f})$
  **if** $\sum_i f_i < 0$ **then** $\mathbf{f} \leftarrow -\mathbf{f}$; **return** $\mathbf{f}$

**function** GreedyRefine$(\mathbf{f}, \mathbf{C}, \mathbf{T})$
  $\mathbf{f} \leftarrow$ ApplyConvention$(\mathbf{f})$
  $\mathbf{M} \leftarrow$ MagnitudeAffinity$(\mathbf{C}, \mathbf{T})$
  $\mathbf{S} \leftarrow$ session block sums of $\mathbf{C}$
  $\mathbf{u} \leftarrow \mathbf{M}\mathbf{f},\quad \mathbf{v} \leftarrow \mathbf{S}\mathbf{f}$
  $P \leftarrow \frac{1}{2}\mathbf{f}^\top \mathbf{u},\quad Q \leftarrow \frac{1}{2}\mathbf{f}^\top \mathbf{v}$
  $\rho_{\mathrm{cur}} \leftarrow \rho(P, Q)$ {Equation S6}
**repeat**
  **for all** parcels $i$ **do**
      $P_i \leftarrow P - 2 f_i u_i$
      $Q_i \leftarrow Q - 2 f_i v_i$
      $g_i \leftarrow \rho(P_i, Q_i)$
  **end for**
    $i^\star \leftarrow \arg\max_i g_i$
  **if** $g_{i^\star} > \rho_{\mathrm{cur}} + \tau_{\mathrm{ref}}$ **then**
      $\mathbf{u} \leftarrow \mathbf{u} - 2 f_{i^\star} \mathbf{M}_{:,i^\star},\quad \mathbf{v} \leftarrow \mathbf{v} - 2 f_{i^\star} \mathbf{S}_{:,i^\star}$
      $f_{i^\star} \leftarrow -f_{i^\star}$
      $P \leftarrow P_{i^\star},\quad Q \leftarrow Q_{i^\star}$
      $\rho_{\mathrm{cur}} \leftarrow g_{i^\star}$
  **end if**
**until** no single-parcel flip improves the metric, or $n_{\mathrm{refine}}\, n$ flips have been accepted
  **return** ApplyConvention$(\mathbf{f})$

#### S1.2 Random search

Random search is the conventional approach to sign flipping and serves as the stochastic baseline. It performs stochastic hill climbing directly on the exact objective $\rho$. Starting from an all-positive sign assignment, each proposal flips a randomly selected subset of parcels and is accepted only if it increases $\rho$. The best solution across $R_r$ independent restarts is retained. Unlike the proposed methods, random search does not use the affinity matrix or greedy refinement.

**Algorithm S2** Random Search (`find_flips`)

**Require:** $\mathbf{C}, \mathbf{T}$; restarts $R_r$, proposals $I_r$, `max_flips`, seed
$\mathbf{f}^\star \leftarrow \mathbf{1},\ m^\star \leftarrow -\infty$
**for** $r = 1$ to $R_r$ **do**
  $\mathbf{f} \leftarrow \mathbf{1},\ m \leftarrow \rho(\mathbf{1})$
  **for** $t = 1$ to $I_r$ **do**
    $\mathbf{f}' \leftarrow \textsc{RandomlyFlip}(\mathbf{f}, \texttt{max\_flips})$
    $m' \leftarrow \mathrm{corr}(\textsc{ApplyFlips}(\mathbf{C}, \mathbf{f}')_{\mathcal{S}}, \mathbf{T}_{\mathcal{S}})$
    **if** $m' > m$ **then**
      $\mathbf{f} \leftarrow \mathbf{f}',\ m \leftarrow m'$
    **end if**
  **end for**
  **if** $m > m^\star$ **then**
    $\mathbf{f}^\star \leftarrow \mathbf{f},\ m^\star \leftarrow m$
  **end if**
**end for**
**return** $\textsc{ApplyConvention}(\mathbf{f}^\star)$

As detailed in Algorithm S2, each of the $R_r$ restarts begins with $\mathbf{f} = \mathbf{1}$. At each of $I_r$ iterations, the number of parcels to flip is drawn uniformly from $\{1, \ldots, \texttt{max\_flips}\}$, and the sign assignment of the corresponding parcels is inverted. The proposed assignment is evaluated by rebuilding and scoring the full $D \times D$ covariance matrix. Each proposal therefore costs $\mathcal{O}(D^2)$, giving an overall complexity of $\mathcal{O}(R_r I_r D^2)$. With the settings used in this study ($R_r = 3$, $I_r = 5{,}000$), random search performs 15,000 evaluations of $\rho$ on a $D \times D$ ($570 \times 570$) covariance matrix per recording session.

#### S1.3 Spectral synchronisation

Spectral synchronisation relaxes the sign constraint to a norm constraint, $\|\mathbf{f}\|^2 = n$, under which the maximiser of $\mathbf{f}^\top \mathbf{M} \mathbf{f}$ is the leading eigenvector of $\mathbf{M}$. The signs of this eigenvector are taken as the initial assignment and polished by greedy refinement. The method involves a single eigendecomposition, draws no random numbers, and has no hyperparameters beyond those of the refinement.

**Algorithm S3** Spectral Synchronisation (`find_flips_spectral`)

**Require:** $\mathbf{C}, \mathbf{T}$
$\mathbf{M} \leftarrow \textsc{MagnitudeAffinity}(\mathbf{C}, \mathbf{T})$
$\mathbf{v} \leftarrow$ eigenvector of $\mathbf{M}$ with the largest eigenvalue {maximiser of $\mathbf{f}^\top \mathbf{M} \mathbf{f}$ over $\|\mathbf{f}\|^2 = n$}
$\mathbf{f} \leftarrow \textsc{ApplyConvention}(\mathrm{sign}(\mathbf{v}))$
$\mathbf{f} \leftarrow \textsc{GreedyRefine}(\mathbf{f}, \mathbf{C}, \mathbf{T})$
**return** $\mathbf{f}$

##### S1.4 Semidefinite programming (SDP) relaxation

The SDP method lifts the problem to the matrix $\mathbf{X} = \mathbf{f}\mathbf{f}^\top$ and relaxes the rank-one constraint while retaining $\mathbf{X} \succeq 0$ and $\mathrm{diag}(\mathbf{X}) = \mathbf{1}$. The resulting SDP is solved using the mixing method, which optimises a low-rank factorisation $\mathbf{X} = \mathbf{V}\mathbf{V}^\top$ by coordinate ascent. The continuous solution is then converted to a discrete sign assignment using Goemans–Williamson hyperplane rounding, retaining the best of $G$ random projections, and the resulting assignment is further improved by greedy refinement. Randomness arises only from the initialisations of the mixing-method restarts and the hyperplanes used for rounding, both of which are controlled by the random seed.

**Algorithm S4** SDP relaxation with Goemans–Williamson rounding (`find_flips_sdp`)

**Require:** $\mathbf{C}, \mathbf{T}$; rank $k$, restarts $R_s$, sweeps $I_s$, GW samples $G$, tolerance $\tau_{\mathrm{SDP}}$, seed  
$\mathbf{M} \leftarrow \text{MagnitudeAffinity}(\mathbf{C}, \mathbf{T})$  
$\mathbf{V} \leftarrow \text{MixingMethod}(\mathbf{M}, k, R_s, I_s)$ {with relaxation $\max_{\mathbf{X} \succeq 0,\, \mathrm{diag}\mathbf{X} = \mathbf{1}} \langle \mathbf{M}, \mathbf{X} \rangle$}  
$\mathbf{f} \leftarrow \text{GWRound}(\mathbf{M}, \mathbf{V}, G)$  
$\mathbf{f} \leftarrow \text{GreedyRefine}(\mathbf{f}, \mathbf{C}, \mathbf{T})$  
**return** $\mathbf{f}$

**function** $\text{MixingMethod}(\mathbf{M}, k, R, I)$ {Burer–Monteiro; unit rows $\mathbf{v}_i \in \mathbb{R}^k$, $\mathbf{X} = \mathbf{V}\mathbf{V}^\top$}  
 best $\leftarrow -\infty$  
**for** $r = 1$ to $R$ **do**  
  initialise $\mathbf{V}$ with random unit-norm rows  
 **for** sweep $= 1$ to $I$ **do**  
    **for** $i = 1..n$: $\mathbf{v}_i \leftarrow \mathrm{normalise}(\sum_{j \neq i} M_{ij} \mathbf{v}_j)$ {coordinate-optimal; raises $\langle \mathbf{M}, \mathbf{X} \rangle$}  
    **if** largest row change $< \tau_{\mathrm{SDP}}$ **then break**  
 **end for**  
  **if** $\langle \mathbf{M}, \mathbf{V}\mathbf{V}^\top \rangle >$ best **then** best $\leftarrow \langle \mathbf{M}, \mathbf{V}\mathbf{V}^\top \rangle$, $\mathbf{V}^\star \leftarrow \mathbf{V}$  
**end for**  
 **return** $\mathbf{V}^\star$

**function** $\text{GWRound}(\mathbf{M}, \mathbf{V}, G)$  
 best $\leftarrow -\infty$  
**for** $s = 1$ to $G$ **do**  
  draw $\mathbf{r} \sim \mathcal{N}(\mathbf{0}, \mathbf{I}_k)$; $\mathbf{f} \leftarrow \mathrm{sign}(\mathbf{V}\mathbf{r})$  
  **if** $\mathbf{f}^\top \mathbf{M} \mathbf{f} >$ best **then** best $\leftarrow \mathbf{f}^\top \mathbf{M} \mathbf{f}$, $\mathbf{f}^\star \leftarrow \mathbf{f}$  
**end for**  
 **return** $\text{ApplyConvention}(\mathbf{f}^\star)$

**Relation to spectral synchronisation.** In terms of $\mathbf{X} = \mathbf{f}\mathbf{f}^\top$, spectral synchronisation solves $\max \langle \mathbf{M}, \mathbf{X} \rangle$ subject to $\mathbf{X} \succeq 0$ and $\mathrm{tr}(\mathbf{X}) = n$. Its optimal value is $n\lambda_{\max}(\mathbf{M})$, attained at $\mathbf{X} = n\, \mathbf{v}_1 \mathbf{v}_1^\top$. In contrast, the SDP relaxation requires every diagonal entry of s$\mathbf{X}$ to equal one. This constraint implies $\mathrm{tr}(\mathbf{X}) = n$, but the converse does not hold, so the SDP has a smaller feasible set than the spectral relaxation. Consequently,

$$n\lambda_{\max}(\mathbf{M}) \geq \max_{\mathbf{X} \succeq 0,\ \mathrm{diag}(\mathbf{X}) = \mathbf{1}} \langle \mathbf{M}, \mathbf{X} \rangle \geq \max_{\mathbf{f} \in \{-1,+1\}^n} \mathbf{f}^\top \mathbf{M} \mathbf{f}, \tag{S1}$$

showing that the spectral relaxation provides a looser upper bound on the discrete optimum.

**Convergence of the mixing method.** The mixing method optimises the low-rank factorisation $\mathbf{X} = \mathbf{V}\mathbf{V}^\top$ by repeatedly updating each row as $\mathbf{v}_i \leftarrow \mathrm{normalise}(\sum_{j \neq i} M_{ij} \mathbf{v}_j)$. Each update maximises the objective over $\mathbf{v}_i$ with all other rows fixed and therefore cannot decrease $\langle \mathbf{M}, \mathbf{V}\mathbf{V}^\top \rangle$. Sweeps over all rows continue until the largest row-wise change falls below the convergence tolerance or the maximum of $I_s$ sweeps is reached. The rank $k = \lceil \sqrt{2n} \rceil + 1 = 10$ satisfies $k(k+1)/2 > n$; under this condition, every second-order critical point of the factorised problem is a global optimum of the SDP for almost all $\mathbf{M}$ (Boumal et al., 2016). In practice, the mixing method has been shown to converge effectively from random initialisations (Wang et al., 2017). The relaxation and rounding have a combined computational complexity of at most $\mathcal{O}(R_s I_s n^2 k + G n^2)$, independent of $D$.

##### S1.5 Loopy belief propagation (BP)

BP treats the parcel signs as binary variables $f_i \in \{-1, +1\}$ in an Ising model, where the affinity $M_{ij}$ determines how strongly a pair of parcels favours the same or opposite signs. Through iterative message passing, BP approximates the marginal distribution of each parcel sign, i.e., the probability of either sign given its interactions with the other parcels. Once the messages converge, the more probable sign of each parcel is selected. Because the parcel graph is fully connected and contains many loops, we use loopy BP with damped updates to improve numerical stability. A small deterministic external field, proportional to each parcel's total coupling, is included to break the global sign symmetry so that the all-zero message configuration is not a fixed point. The method is deterministic, and the resulting sign assignment is further improved by greedy refinement.

**Algorithm S5** Loopy Belief Propagation (`find_flips_belief_propagation`)

**Require:** $\mathbf{C}, \mathbf{T}$; iterations $I_b$, inverse temperature $\beta$, damping $\lambda$, field strength $\epsilon$, tolerance $\tau_{\mathrm{BP}}$

$\mathbf{M} \leftarrow \textsc{MagnitudeAffinity}(\mathbf{C}, \mathbf{T})$

$\tilde{\mathbf{M}} \leftarrow \mathbf{M} / \max_{ij} |M_{ij}|$ {normalise coupling scale}

$h_i \leftarrow \epsilon \, (\sum_j M_{ij}) / \max_i |\sum_j M_{ij}|$ {symmetry-breaking field}

$u_{i \to j} \leftarrow 0 \; \forall i, j$ {cavity messages}

**for** $t = 1$ to $I_b$ **do**

$\quad \mathrm{cav}_{i \to j} \leftarrow h_i + \sum_{k \neq j} u_{k \to i}$ {cavity field on $i$ excluding $j$; computed as $h_i + \sum_k u_{k \to i} - u_{j \to i}$}

$\quad \tilde{u}_{i \to j} \leftarrow \operatorname{artanh}(\tanh(\beta \tilde{M}_{ij}) \tanh(\mathrm{cav}_{i \to j})), \;\; \tilde{u}_{i \to i} \leftarrow 0$

$\quad u^{\mathrm{new}} \leftarrow \lambda u + (1 - \lambda) \tilde{u}$ {damped update}

$\quad \delta \leftarrow \max_{i,j} |u^{\mathrm{new}}_{i \to j} - u_{i \to j}|$

$\quad u \leftarrow u^{\mathrm{new}}$

$\quad b_i \leftarrow h_i + \sum_k u_{k \to i}$

$\quad \mathbf{f} \leftarrow \operatorname{sign}(\mathbf{b})$

$\quad$**if** $\delta < \tau_{\mathrm{BP}}$ **then break**

**end for**

$\mathbf{f} \leftarrow \textsc{GreedyRefine}(\textsc{ApplyConvention}(\mathbf{f}), \mathbf{C}, \mathbf{T})$

**return** $\mathbf{f}$

**Model and update equations.** As described in Section 2.2.5, BP approximates the marginal distribution of the Ising model

$$p(\mathbf{f}) \propto \exp\left(\beta \sum_{i<j} \tilde{M}_{ij} f_i f_j + \sum_i h_i f_i\right), \qquad \tilde{\mathbf{M}} = \mathbf{M} / \max_{ij} |M_{ij}|, \qquad h_i = \epsilon \, \frac{\sum_j M_{ij}}{\max_l |\sum_j M_{lj}|}. \tag{S2}$$

Here, the affinity matrix is scale-normalised such that its largest absolute entry is one, giving the inverse temperature $\beta$ the same meaning across recordings. The external field $h_i$ is small ($\epsilon = 10^{-3}$) and deterministic; it breaks the symmetry between $\mathbf{f}$ and $-\mathbf{f}$, without which the all-zero message may become a fixed point for the updates.

A sum-product message $u_{i \to j}$ represents the influence of parcel $i$ on the sign of parcel $j$. When updating this message, parcel $i$ combines its external field with the messages received from all parcels except $j$:

$$\tilde{u}_{i \to j} = \operatorname{artanh}\Big( \tanh(\beta \tilde{M}_{ij}) \tanh\big(h_i + \textstyle\sum_{k \neq j} u_{k \to i}\big) \Big) \qquad \text{where } \; i \neq j, \tag{S3}$$

with all messages initialised to zero and no message from a parcel to itself ($u_{i \to i} = 0$). The term $h_i + \sum_{k \neq j} u_{k \to i}$ is the cavity field of Algorithm S5, quantifying the evidence on parcel $i$ from its external field and from all parcels other than $j$. Since $u_{i \to i} = 0$, it equals $h_i + \sum_k u_{k \to i} - u_{j \to i}$, which is how it is computed in the implementation, for all pairs at once. To improve convergence on the fully connected graph, the new messages are damped as $u_{i \to j} \leftarrow \lambda u_{i \to j} + (1 - \lambda) \tilde{u}_{i \to j}$. Message passing stops when the largest change falls below the tolerance or after $I_b$ iterations.

The marginal belief for parcel $i$ is represented by $b_i = h_i + \sum_k u_{k \to i}$, and the more probable sign is selected as $f_i = \operatorname{sign}(b_i)$ before greedy refinement. Approximate message passing, a related simplification of BP for dense graphs, has been analysed under planted synchronisation models (Perry et al., 2018). We use loopy BP directly because the $n^2$ messages are inexpensive for $n = 38$ and the large-$n$ assumptions of that analysis do not hold here.

### S2 Relationship between the affinity and the correlation objectives

The existing sign-flipping approach maximises the Pearson correlation $\rho(\mathbf{f})$ between the sign-flipped session covariance and the template covariance (Equation 4), whereas the proposed methods optimise the quadratic objective $\mathbf{f}^\top \mathbf{M}\mathbf{f}$ derived from the affinity matrix $\mathbf{M}$. Here, we establish the relationship between these two objectives. We first derive an exact expression for $\rho$ in terms of two quadratic forms and then identify the additional terms that distinguish it from $\mathbf{f}^\top \mathbf{M}\mathbf{f}$. We show that these terms are small in the datasets considered here, motivating the use of the affinity-based objective followed by greedy refinement on the exact correlation.

**Covariance entries for computing the objective.** The correlation metric $\rho$ is computed over the entries of the set $\mathcal{S} = \{(a, b) : b \geq a + E\}$, corresponding to the upper triangle of the $D \times D$ covariance matrix after excluding a diagonal band of width $E$ ($|\mathcal{S}| = 154{,}290$). This exclusion removes all within-parcel entries, since two embedded dimensions belonging to the same parcel satisfy $|b - a| \leq E - 1$. Such entries are unaffected by sign flipping and therefore contain no information about the parcel signs. The band also excludes entries between adjacent parcels that lie within $E$ positions of the diagonal, corresponding to pairs of lagged copies with the smallest separation in the embedding. All entries retained in $\mathcal{S}$ therefore relate two different parcels, such that $p(a) < p(b)$ for every $(a, b) \in \mathcal{S}$. We denote by $\mathcal{S}_{ij}$ the subset of these entries belonging to the block for parcels $i < j$.

**Closed form of the metric.** Index the compared entries by $\ell = 1, \ldots, |\mathcal{S}|$, and let $c_\ell = C_{ab}$ and $t_\ell = T_{ab}$ denote the corresponding entries of the unflipped session and template covariances. Applying a sign assignment $\mathbf{f}$ multiplies the session entry by $s_\ell = f_{p(a)} f_{p(b)} \in \{-1, +1\}$. The resulting Pearson correlation is

$$\rho(\mathbf{f}) = \frac{\frac{1}{|\mathcal{S}|} \sum_\ell s_\ell c_\ell t_\ell - \bar{a}(\mathbf{f})\, \bar{t}}{\sqrt{\frac{1}{|\mathcal{S}|} \sum_\ell (s_\ell c_\ell)^2 - \bar{a}(\mathbf{f})^2}\; \sigma_t}, \qquad \bar{a}(\mathbf{f}) = \frac{1}{|\mathcal{S}|} \sum_\ell s_\ell c_\ell, \tag{S4}$$

where $\bar{t}$ and $\sigma_t$ are the mean and standard deviation of the template entries $\{t_\ell\}$ and are independent of $\mathbf{f}$. Furthermore, sign-flipping does not change the squared magnitude of a session entry, since $(s_\ell c_\ell)^2 = c_\ell^2$ for $s_\ell \in \{-1, +1\}$. Hence, the mean square $K = \frac{1}{|\mathcal{S}|} \sum_\ell (s_\ell c_\ell)^2 = \frac{1}{|\mathcal{S}|} \sum_\ell c_\ell^2$ is also independent of the sign assignment.

Grouping the compared entries by parcel pair, the two sign-dependent sums can be written as quadratic forms involving the affinity matrix $\mathbf{M}$ and the session block-sum matrix $\mathbf{S}$:

$$\sum_\ell s_\ell c_\ell t_\ell = \sum_{i<j} f_i f_j M_{ij} = \tfrac{1}{2} \mathbf{f}^\top \mathbf{M}\mathbf{f} = P(\mathbf{f}), \qquad \sum_\ell s_\ell c_\ell = \sum_{i<j} f_i f_j S_{ij} = \tfrac{1}{2} \mathbf{f}^\top \mathbf{S}\mathbf{f} = Q(\mathbf{f}), \tag{S5}$$

Substituting these expressions into Equation S4 gives

$$\rho(\mathbf{f}) = \frac{P(\mathbf{f})/|\mathcal{S}| - \bar{a}(\mathbf{f})\, \bar{t}}{\sqrt{K - \bar{a}(\mathbf{f})^2}\; \sigma_t}, \qquad \bar{a}(\mathbf{f}) = Q(\mathbf{f})/|\mathcal{S}|. \tag{S6}$$

Empirically, we verified that Equation S6 reproduces the correlation computed directly from the full sign-flipped covariance to machine precision.

**Efficient evaluation during greedy refinement.** The closed form in Equation S6 allows the exact correlation objective to be evaluated without reconstructing the full flipped covariance for every candidate flip. During greedy refinement, we maintain the vectors $\mathbf{u} = \mathbf{M}\mathbf{f}$ and $\mathbf{v} = \mathbf{S}\mathbf{f}$. Flipping parcel $i$ changes the two quadratic forms as

$$P \leftarrow P - 2 f_i u_i, \qquad Q \leftarrow Q - 2 f_i v_i. \tag{S7}$$

Thus, rather than recomputing the quadratic forms or reconstructing the full $D \times D$ flipped covariance for each candidate, the new values of $P$ and $Q$ can be obtained directly from the maintained vectors. Substituting these updated values into the closed-form expression for $\rho$ requires only a fixed number of arithmetic operations, allowing each candidate flip to be evaluated in constant time.

**Difference between the correlation and affinity objectives.** Equation S6 shows that two sign-dependent terms distinguish $\rho(\mathbf{f})$ from the quadratic affinity objective $\mathbf{f}^\top \mathbf{M}\mathbf{f}$. The first is the centring term $\bar{a}(\mathbf{f})\bar{t} = Q(\mathbf{f})\bar{t}/|\mathcal{S}|$ in the numerator. Because this term is also quadratic in $\mathbf{f}$, it could in principle be incorporated into a modified affinity $\mathbf{M} - \bar{t}\mathbf{S}$. In practice, however, the template mean $\bar{t}$ is small: $7.8 \times 10^{-4}$ for Cam-CAN, $-9.7 \times 10^{-4}$ for LEMON, and $-1.6 \times 10^{-4}$ for Wakeman-Henson, corresponding to 0.7–3.8% of $\sigma_t$.

The second term is $\bar{a}(\mathbf{f})^2$ in the denominator. This term is quartic in $\mathbf{f}$ and therefore cannot be absorbed into any quadratic objective. By the Cauchy–Schwarz inequality, $\bar{a}(\mathbf{f})^2 \leq K$ for any sign assignment. Empirically, the median ratio $\bar{a}(\mathbf{f})^2/K$ across recordings is of order $10^{-4}$ for the applied sign assignments in all three datasets, indicating that positive and negative entries largely cancel when computing the mean. Neglecting these two terms gives

$$\rho(\mathbf{f}) \approx \frac{P(\mathbf{f})}{|\mathcal{S}|\sqrt{K}\,\sigma_t} = c\,\mathbf{f}^\top \mathbf{M}\mathbf{f}, \qquad c = \frac{1}{2|\mathcal{S}|\sqrt{K}\,\sigma_t} > 0. \tag{S8}$$

**Consequences for the methods.** When the two additional terms are small, maximising $\mathbf{f}^\top \mathbf{M}\mathbf{f}$ provides an approximation to maximising $\rho(\mathbf{f})$, with the two objectives differing primarily by the positive scale factor $c$. The approximation is not exact: the neglected terms remain sign-dependent, and the denominator term cannot be incorporated into a quadratic affinity. Moreover, the spectral, SDP, and BP methods themselves solve relaxations or approximations of the discrete affinity problem and therefore need not return its exact maximiser. For these reasons, each proposed method concludes with greedy refinement using the exact correlation in Equation S6. This final step directly optimises the original sign-flipping objective, and $\rho$ is consequently used as the common measure of solution quality across all methods.

### S3 Summary of the sign-flipping performance and computational cost

Here, for each sign-flipping method, we summarise the after-flip correlation $\rho$, measured wall-clock time and speed-up relative to random search, time and memory complexity, and stability of the solution across random seeds. These quantities were evaluated as described in Sections 2.5.1, 2.5.3, and 2.5.4, and their distributions are shown in Figures 2, 4, and S7. In Table S2, panel (a) reports the dataset-specific values, whereas panel (b) outlines the method-specific properties that are independent of the dataset. SDP achieved the highest mean after-flip correlation in all three datasets while running more than two orders of magnitude faster than random search.

Table S2: **Overall performance and computational properties of the sign-flipping methods.** (a) After-flip correlation and computational cost in each dataset. (b) Properties of each method that are independent of the dataset. Mathematical symbols are defined in Table S1.

*(a) Dataset-specific values*

| Dataset | Method | After-flip $\rho$[*] | Wall-clock (ms)[†] | Speed-up[‡] |
| --- | --- | --- | --- | --- |
| Cam-CAN ($N = 95$) | SDP | $\mathbf{0.170 \pm 0.022}$ | 335.8 [230.0–585.6] | $214\times$ |
| | Random | $0.166 \pm 0.022$ | 71,812.0 [71,641.2–71,982.4] | $1\times$ |
| | Spectral | $0.162 \pm 0.021$ | 27.9 [27.7–28.0] | $2{,}575\times$ |
| | BP | $0.165 \pm 0.023$ | 31.5 [28.1–36.8] | $2{,}282\times$ |
| LEMON ($N = 124$) | SDP | $\mathbf{0.178 \pm 0.020}$ | 461.1 [357.4–907.4] | $154\times$ |
| | Random | $0.172 \pm 0.021$ | 71,108.6 [70,788.0–71,346.5] | $1\times$ |
| | Spectral | $0.171 \pm 0.021$ | 27.7 [27.6–27.9] | $2{,}566\times$ |
| | BP | $0.172 \pm 0.021$ | 37.4 [30.0–37.6] | $1{,}900\times$ |
| Wakeman–Henson ($N = 113$) | SDP | $\mathbf{0.195 \pm 0.112}$ | 549.0 [327.7–1,175.0] | $132\times$ |
| | Random | $0.192 \pm 0.113$ | 72,189.1 [71,986.5–72,348.7] | $1\times$ |
| | Spectral | $0.190 \pm 0.114$ | 27.7 [27.6–27.8] | $2{,}608\times$ |
| | BP | $0.193 \pm 0.113$ | 29.3 [27.6–37.1] | $2{,}465\times$ |

*(b) Method-specific properties*

| Method | Time complexity[§] | Memory[§] | Seed-stable[¶] | Speed-up[‡] |
| --- | --- | --- | --- | --- |
| SDP | $\mathcal{O}(D^2 + R_s I_s n^2 k + G n^2)$ | $\mathcal{O}(D^2)$ | Y | $163\times$ |
| Random | $\mathcal{O}(R_r I_r D^2)$ | $\mathcal{O}(D^2)$ | N | $1\times$ |
| Spectral | $\mathcal{O}(D^2 + n^3)$ | $\mathcal{O}(D^2)$ | Y | $2{,}583\times$ |
| BP | $\mathcal{O}(D^2 + I_b n^2)$ | $\mathcal{O}(D^2)$ | Y | $2{,}203\times$ |

[*] Pearson correlation between the sign-flipped TDE covariance of each session and the template covariance over $\mathcal{S}$ (Equation 4), reported as mean $\pm$ standard deviation over all non-template sessions ($N$). Higher values indicate better alignment with the template.

[†] Median [interquartile range] over the same 20 non-template sessions per dataset, including greedy refinement for the proposed methods; each value is the median of five repetitions on a single CPU core (see Section 2.5.3).

[‡] Ratio of the median wall-clock time of random search to that of the method. In panel (b), the speed-up is the geometric mean across the three datasets.

[§] Dominant per-session computational costs, excluding TDE covariance estimation, which is common to all methods. The $\mathcal{O}(D^2)$ time term corresponds to constructing $\mathbf{M}$ and $\mathbf{S}$ from the covariances. Greedy refinement adds $\mathcal{O}(n_{\mathrm{refine}}\, n^2)$ time, which is negligible relative to the dominant terms. All methods require $\mathcal{O}(D^2)$ memory to store the two $D \times D$ covariance matrices.

[¶] Whether the after-flip correlation is unchanged across random seeds. Spectral synchronisation and BP draw no random numbers and are therefore deterministic. SDP is seeded but empirically seed-insensitive: across five seeds, the median per-session standard deviation of $\rho$ was 0 in all three datasets (with maximum $3.2 \times 10^{-3}$). For random search, the median per-session standard deviation was 2.5–4.3 $\times\ 10^{-3}$, indicating that different seeds lead to solutions of different quality (Figure S7).

### S4 Supporting Figures

This section presents supplementary figures that complement the results reported in the main text. Figures S1–S4 extend the analyses of sign-flipping performance, flip-decision agreement, and static TDE covariances from Cam-CAN to the LEMON (resting-state EEG) and Wakeman-Henson (task MEG) datasets, showing that the main findings are consistent across recording modalities and experimental paradigms. Figures S5–S7 present additional analyses summarised in the main text: the dynamic resting-state networks inferred from the SDP sign-flipped Cam-CAN data (Figure S5), the HMM observation-model covariances obtained with each method (Figure S6), and the stability of random search and SDP across random seeds (Figure S7).

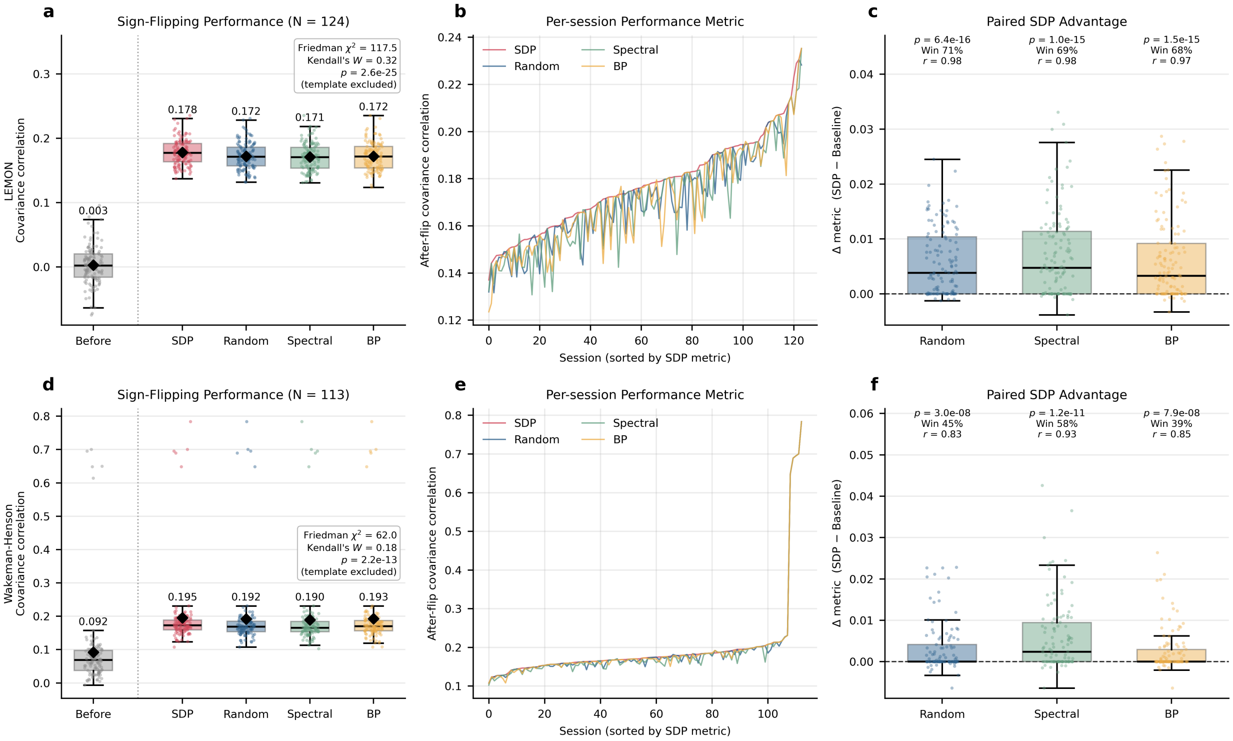


Figure S1: **Sign-flipping performance metrics on the reproducibility datasets.** Sign-flipping performance on the LEMON (top) and Wakeman-Henson (bottom) datasets. For each dataset, **(a, d)** correlation between each session and the template before (grey; identical for all methods) and after sign-flipping for each method, shown as box plots with individual sessions overlaid as jittered points. The black diamond marks the group mean, whose value is given above each box, and the inset reports the Friedman omnibus test across the four methods. **(b, e)** The per-session correlation metric plotted as one line per method, with sessions ordered along the x-axis by their SDP value. **(c, f)** Paired advantage of SDP as the within-session difference for each of the three other methods, shown as box plots with jittered points and a dashed line at zero (i.e., no difference). Each comparison is annotated with the Holm-corrected Wilcoxon signed-rank $p$ value, the SDP win rate (percentage of sessions for which SDP exceeds the baseline), and the matched-pairs rank-biserial effect size $r$.

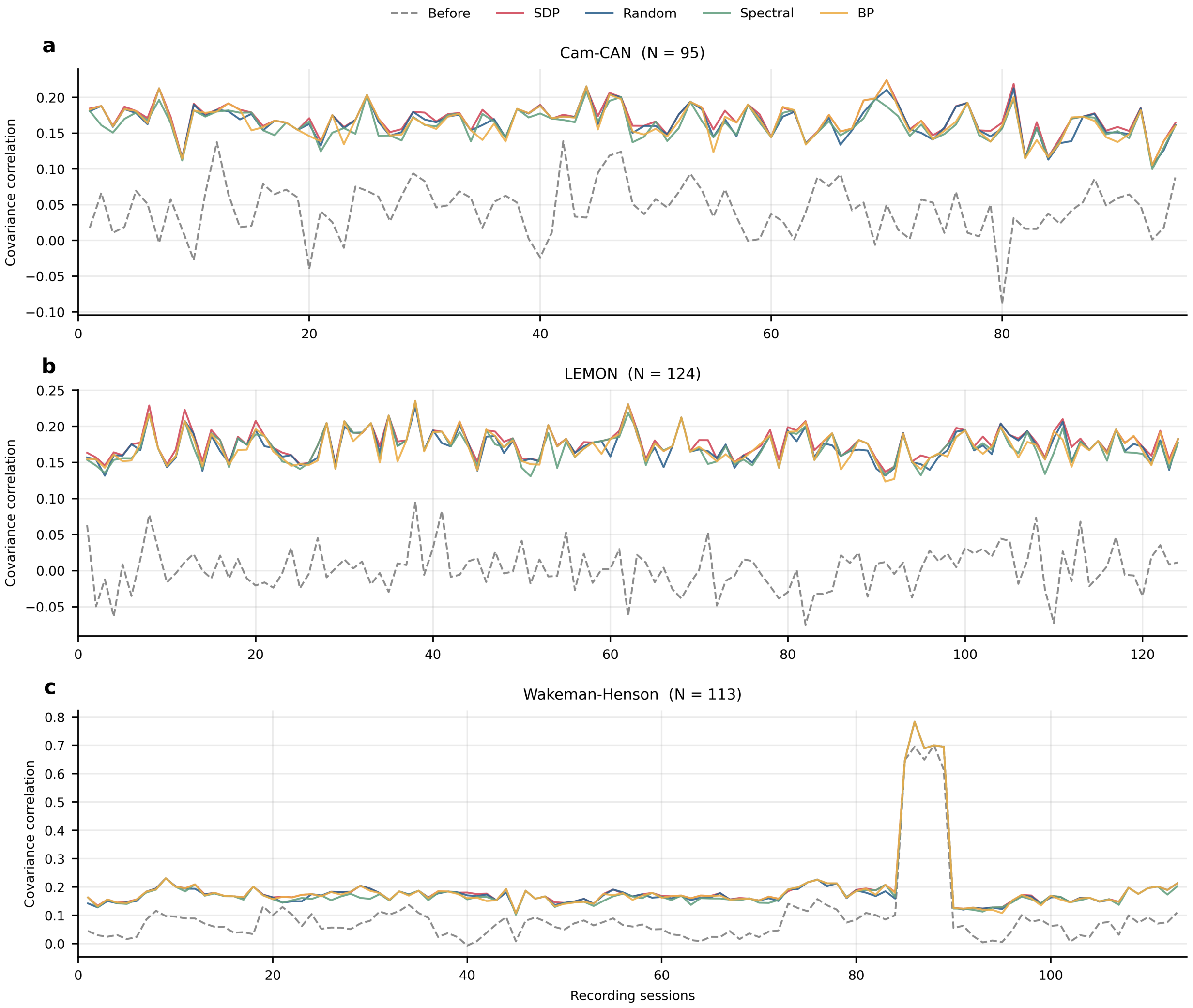


Figure S2: **Sign flipping produces consistent template alignment across all three datasets.** Covariance correlation with the template for every non-template session, ordered by session identifier, with one row per dataset. Each panel overlays the before-flip metric (grey dashed line) and the four after-flip curves. Before-flip correlation is low for nearly all sessions, indicating that template alignment is predominantly produced by sign-flipping. The exception is the five Wakeman-Henson runs from the participant who provided the template, which are already highly correlated with it before flipping. The four methods largely overlap after sign-flipping, showing that the overall session-wise pattern is preserved across methods.

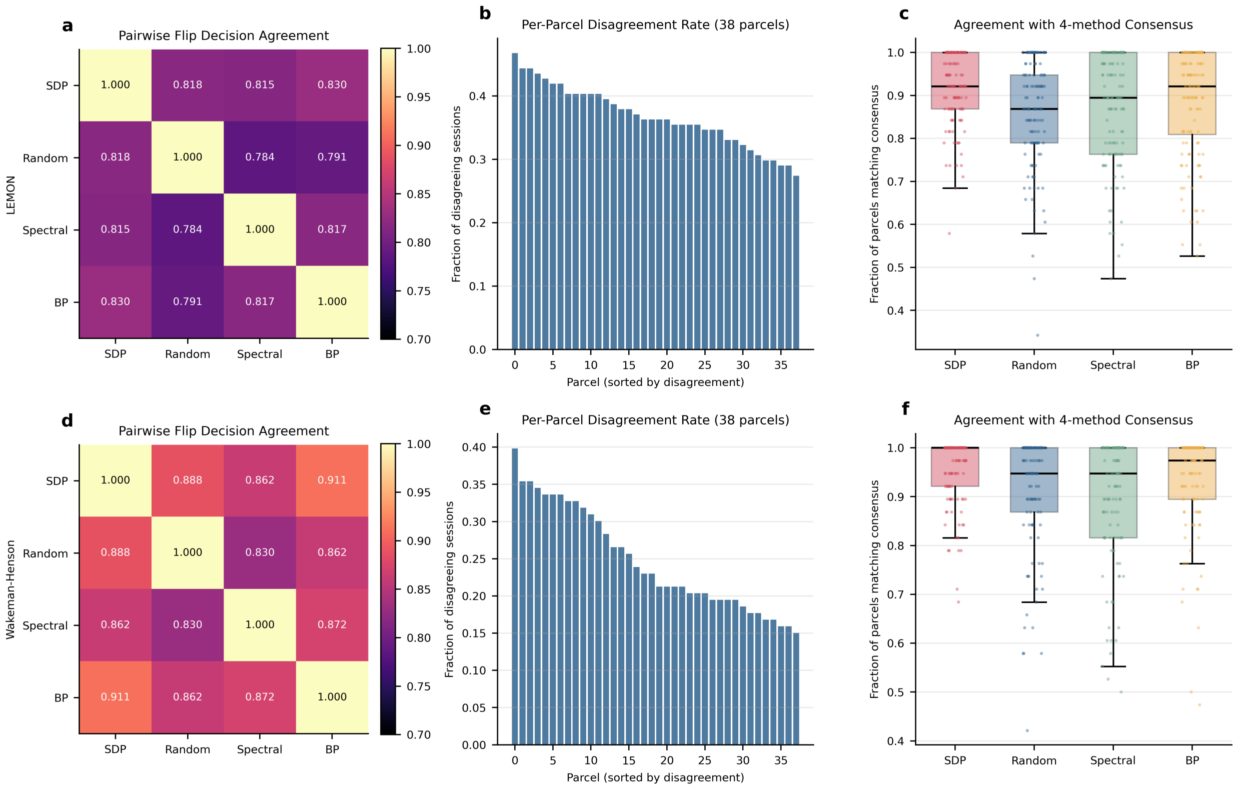


Figure S3: **Flip decisions agree across sign-flipping methods on the reproducibility datasets.** Flip-decision agreement on the LEMON (top) and Wakeman-Henson (bottom) datasets, reproducing Figure 3. **(a, d)** Pairwise flip-decision agreement as the fraction of the 38 parcels on which each pair of methods assigns the same sign (averaged across sessions). **(b, e)** Per-parcel disagreement rate. For each parcel, the fraction of sessions for which the four methods are not unanimous on the flip, sorted in descending order. **(c, f)** Agreement with four-method majority consensus for each method, shown as box plots with jittered points across sessions. SDP shows the highest mean agreement with the consensus on both datasets, consistent with our results in Section 3.2.

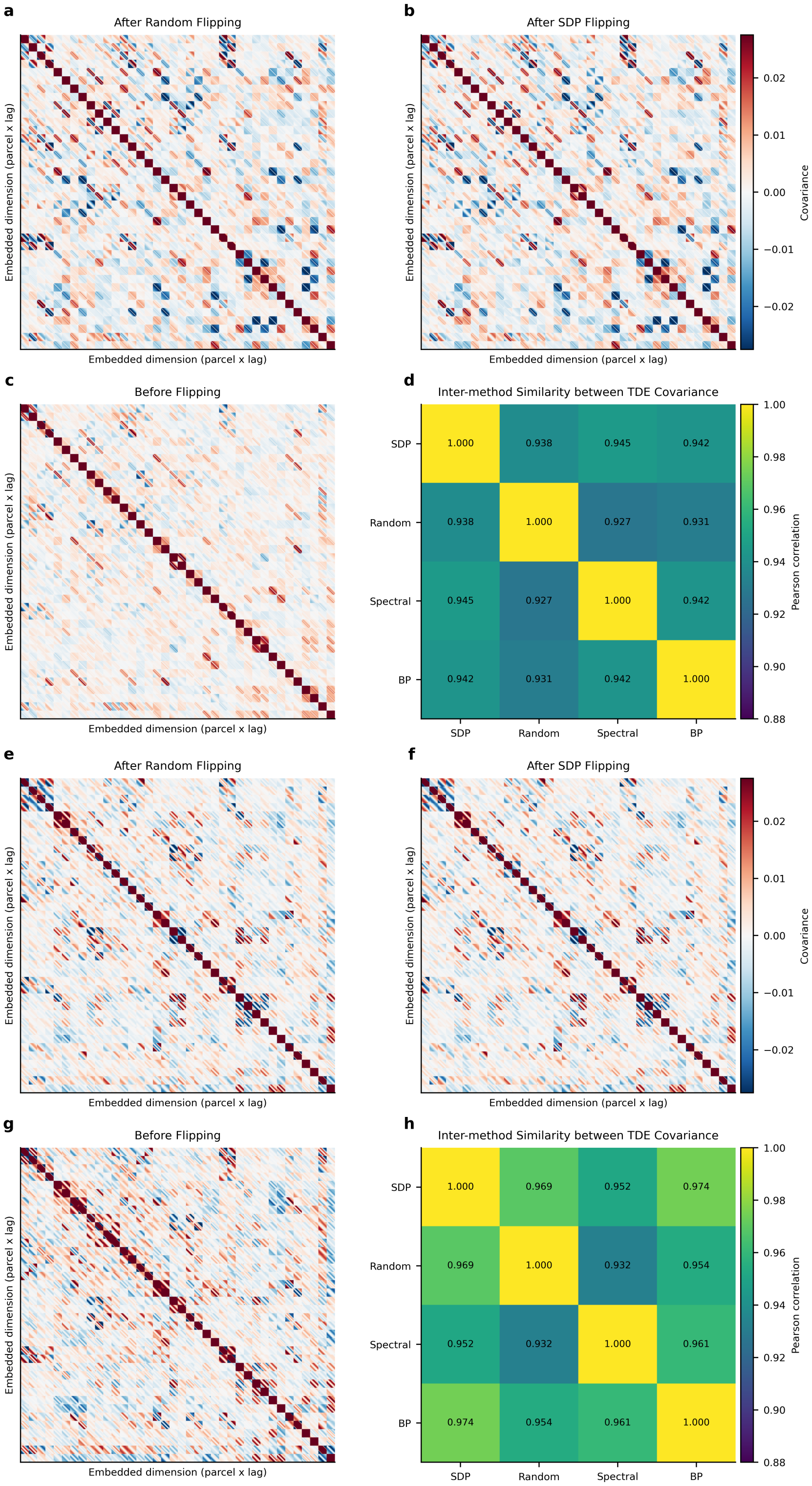


Figure S4: **TDE covariance agreement reproduces on the EEG rest and MEG task datasets.** Group-level TDE covariance matrices on LEMON and Wakeman-Henson ($N = 125$ and $114$ sessions, respectively, template included), displayed as heatmaps with the parcel $\times$ lag block structure. Heatmaps are shown for **(a, e)** after random sign-flipping, **(b, f)** after SDP sign-flipping, and **(c, g)** before any flipping on a shared colour scale. **(d, h)** Between-method similarity of the TDE covariance matrices over cross-parcel entries.

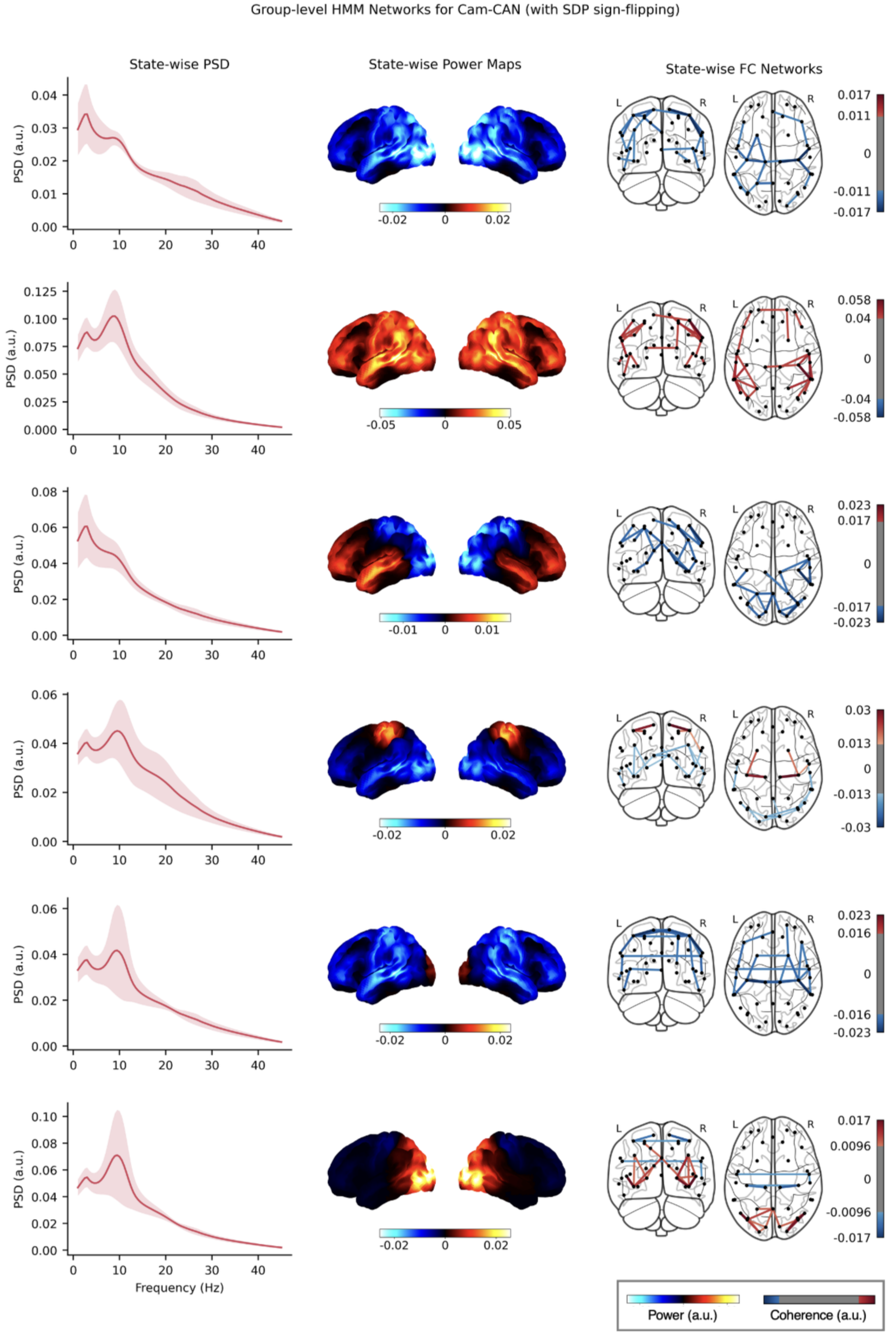


Figure S5: **SDP sign-flipped data recover the canonical resting-state networks.** Group-level HMM networks (6 states) inferred from the SDP sign-flipped Cam-CAN data, reproducing Figure 5b in Cho et al. (2024). **(Left)** State-wise group-level PSD, averaged across parcels, with shading denoting $\pm 1$ standard deviation across parcels. **(Middle)** State-wise group-level power map (1–20 Hz), visualised over the source-level parcellation relative to the across-state mean. **(Right)** State-wise group-level coherence FC network (1–20 Hz), showing the strongest 3% of connections relative to the across-state mean. The six states correspond to recognisable resting-state networks and reproduce the network repertoire previously obtained using random-search sign-flipping.

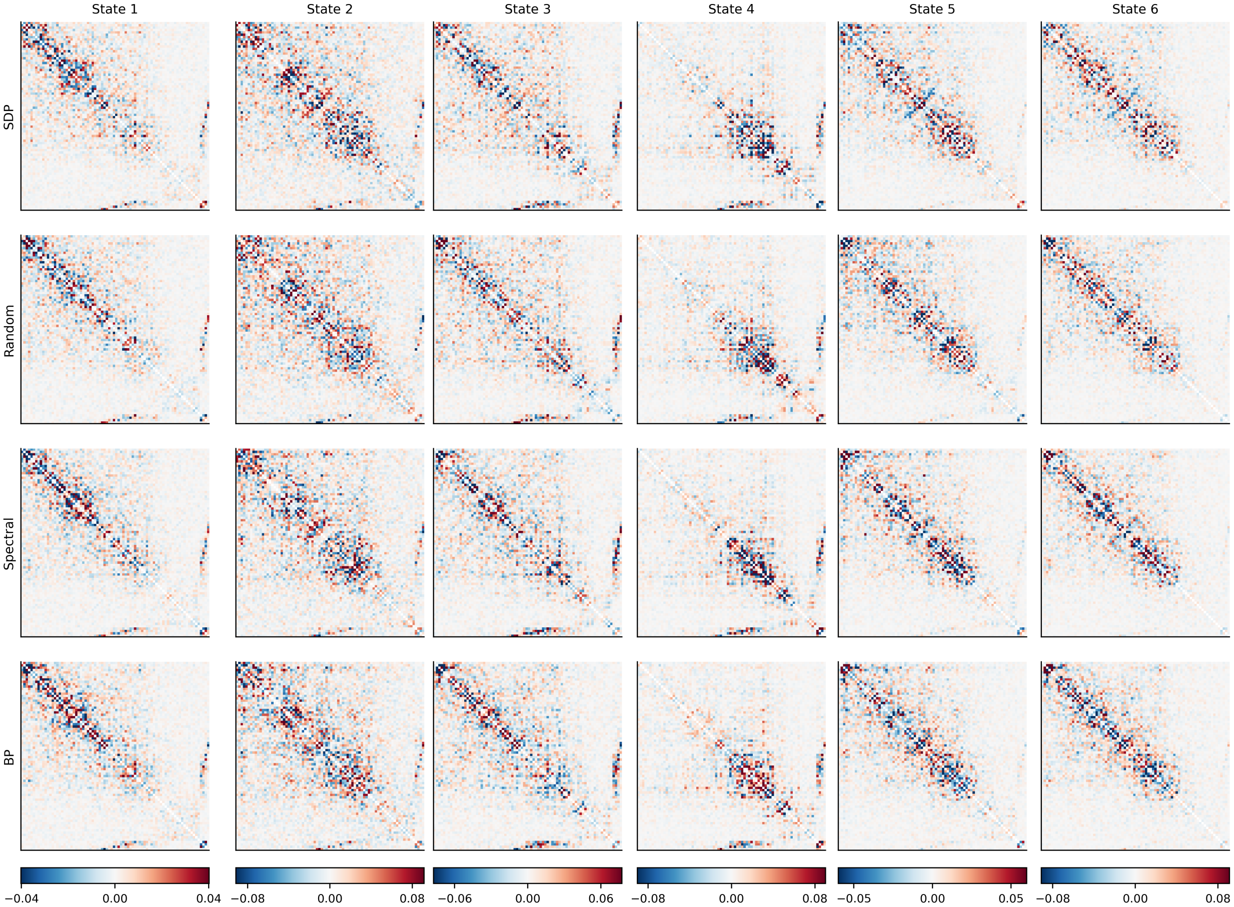


Figure S6: **State observation-model covariances are qualitatively consistent across the methods.** State-wise observation model covariance matrices for Cam-CAN, arranged by method and HMM state. The diagonals are blanked so that the off-diagonal structure is visible. Note that the comparison here should be held qualitative only. Since each method's data were prepared with an independent PCA basis before TDE-HMM fitting, patterns are comparable within a column, but absolute values are not directly interchangeable across methods.

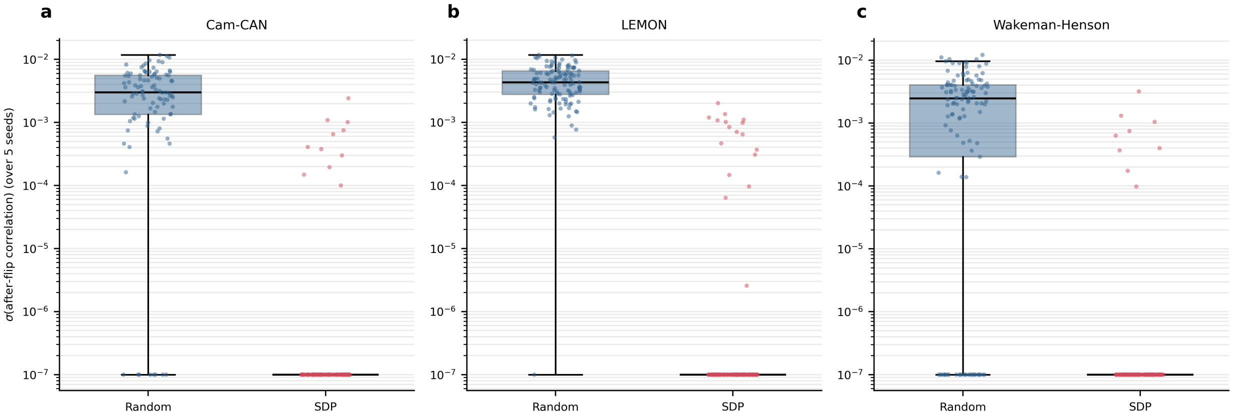



Figure S7: **SDP is reproducible and roughly seed-insensitive, whereas the random search is seed-determinative.** Seed stability of the two stochastic methods, random search and SDP, on the **(a)** Cam-CAN, **(b)** LEMON, and **(c)** Wakeman-Henson datasets. For each session, the after-flip correlation metric was recomputed using five random seeds, and its standard deviation across seeds is shown on a log scale as box plots with individual sessions overlaid as jittered points. Sessions with zero standard deviation (identical results across all five seeds) are plotted at $10^{-7}$ for visualisation. The deterministic spectral and BP methods draw no random numbers and are therefore omitted.

### S5 Inter-method similarity of dynamic state network features

Table S3 reports the similarity between the group-level state network features obtained with SDP and all other sign-flipping methods, quantified using the Pearson correlation. Prior to comparison, the arbitrary ordering of HMM states was matched to that of SDP as described in the main text. We compared four features: state-specific multitaper PSDs, state power maps, state coherence networks, and HMM transition probability matrices. Correlations close to 1 across all features and datasets indicate that the inferred network dynamics are highly consistent across sign-flipping methods.

Table S3: **Comparison of dynamic state network features across sign-flipping methods.** Pearson correlations between the group-level state network features obtained with SDP and the remaining methods, after matching the HMM states to SDP. Higher values indicate greater similarity (maximum 1).

| Dataset | Method | State PSD | State power | State coherence | Trans. prob.[†] |
|---|---|---|---|---|---|
| Cam-CAN | Random | 1.0000 | 1.0000 | 0.9992 | 1.0000 |
| | Spectral | 1.0000 | 1.0000 | 0.9991 | 1.0000 |
| | BP | 1.0000 | 1.0000 | 0.9992 | 1.0000 |
| LEMON | Random | 1.0000 | 1.0000 | 0.9998 | 1.0000 |
| | Spectral | 1.0000 | 0.9999 | 0.9997 | 1.0000 |
| | BP | 0.9999 | 0.9997 | 0.9994 | 1.0000 |
| Wakeman–Henson | Random | 1.0000 | 1.0000 | 0.9997 | 1.0000 |
| | Spectral | 0.9999 | 0.9999 | 0.9995 | 1.0000 |
| | BP | 1.0000 | 1.0000 | 0.9998 | 1.0000 |

[†] HMM state transition probabilities.
